# DDX60 and thioredoxin define a distinct translation initiation machinery in apicomplexan parasites

**DOI:** 10.64898/2026.12.10.772929

**Authors:** Fengrong Wang, Wenzhao Dong, Mayara Lucia Del Cistia, Ivan Bagaric, Rodolfo Murguia, Amanda Falzetta, Jim Clauwaert, Elisha Mugo, Scott Becker, Slavica Pavlovic-Djuranovic, John R Prensner, Yaser Hashem, Jonathan Bohlen, Vern B. Carruthers, Jailson Brito Querido

## Abstract

Apicomplexan parasites, including *Toxoplasma gondii* and *Plasmodium* spp., present unique challenges for mRNA translation initiation due to their unusually long 5′ untranslated regions (UTRs) and ability to sustain protein synthesis under oxidative stress. However, the structure and precise composition of their translation initiation machinery remain elusive. Here, we used cryo-electron microscopy (cryoEM) to determine the structure of a native *T. gondii* translation pre-initiation complex at 3.0 Å resolution. The structure reveals unexpected roles for the RNA helicase DDX60 and thioredoxin in translation initiation. Consistent with these structural findings, ribosome profiling and quantitative mass spectrometry following DDX60 depletion demonstrate that DDX60 promotes efficient translation of a subset of mRNAs, and its depletion induces ribosome accumulation on the AUG start codon. Functional studies further establish that DDX60 is essential for parasite replication. Together, these findings provide mechanistic insight into apicomplexan translation initiation and reveal parasite-specific features of the translation machinery that distinguish these organisms from their mammalian hosts and may represent targets for therapeutic intervention.

## Introduction

Apicomplexan parasites, including *Toxoplasma gondii*, the etiologic agent of toxoplasmosis, and *Plasmodium* spp., the causative agents of malaria, possess some of the longest 5′ untranslated regions (UTRs) described in eukaryotes. In *T. gondii*, the median 5′ UTR is ∼800 nucleotides^1,2^, approximately fourfold longer than the ∼200-nucleotide leaders typical of human mRNAs^3^. These unusually long 5′ UTRs are predicted to impose substantial demands on the translation initiation machinery, particularly during ribosomal scanning and start-codon selection^1,4^. *T. gondii* is an obligate intracellular parasite capable of infecting virtually any nucleated cell in warm-blooded animals^5^. Although infection is generally asymptomatic in immunocompetent individuals, it can cause severe disease in immunocompromised patients and during congenital infection^6^. A defining feature of *T. gondii* biology is its ability to transition between rapidly replicating tachyzoites and slow-growing bradyzoites, which establish persistent tissue cysts that are refractory to current therapies^7,8^. This developmental transition requires extensive remodeling of gene expression and the parasite proteome to support adaptation to distinct cellular environments^9,10^. Despite the likely importance of translational regulation in this process, the molecular mechanisms underlying mRNA translation during parasite growth, stress adaptation, and differentiation remain poorly understood^11–13^.

mRNA translation proceeds through four major stages: initiation, elongation, termination, and ribosome recycling^14–16^. Although each stage is tightly regulated, initiation represents a major rate-limiting and regulatory step in protein synthesis^17^. Translation initiation begins with the assembly of the 43S pre-initiation complex (43S), comprising the 40S ribosomal subunit, eukaryotic initiation factor 1 (eIF1), eIF1A, eIF3 (13 subunits in mammals), eIF5, and the eIF2-GTP-Met-tRNA_i_^Met^ ternary complex^17^. In parallel, the cap-binding eIF4F complex binds the 5′ end of the mRNA and promotes recruitment of the 43S complex, resulting in formation of the 48S translation initiation complex (48S)^17^. During canonical initiation, the DEAD-box RNA helicase eIF4A (DDX2), together with its cofactor eIF4B, facilitates 5′-to-3′ ribosomal scanning by unwinding RNA secondary structures within the 5′ UTR^18^. However, eIF4A has relatively weak intrinsic helicase activity^19–21^, and efficient scanning through long and highly structured 5′ UTRs requires additional RNA helicases, including the mammalian DExH-box helicase DHX29^22–24^. Strikingly, despite possessing exceptionally long 5′ UTRs^1,2,25^, apicomplexan parasites lack a recognizable DHX29 homolog. This apparent paradox raises a fundamental mechanistic question: how do apicomplexan ribosomes efficiently scan their unusually long and potentially structured 5′ UTRs during translation initiation?

Another defining feature of apicomplexan biology is their exposure to oxidative stress from the host cell and their reliance on dedicated antioxidant defenses to survive it^26^. This is particularly relevant to *T. gondii* pathogenesis, as the parasite must withstand host-derived reactive oxygen species during infection^27^. Notably, during acute infection, *T. gondii* preferentially infects macrophages *in vivo*^28–30^, where it is exposed to reactive oxygen species (ROS) generated as part of the host antimicrobial response. Oxidative stress is even more pronounced in *Plasmodium* spp., where heme released during hemoglobin digestion is well known to promote the generation of harmful ROS^31,32^. Although oxidative stress broadly affects cellular physiology and is known to activate the *T. gondii* kinase eIF2K-B^33^, its direct and global effects on translation initiation in apicomplexan parasites remain largely unexplored. In other eukaryotic systems, redox signaling can activate the integrated stress response (ISR)^34^, leading to global repression of translation initiation^35^. However, whether redox-regulatory proteins directly associate with and modulate the distinct translation initiation machinery of apicomplexan parasites remains unknown.

While the structural and mechanistic basis of translation initiation has been extensively characterized in yeast, trypanosomes, and mammals^17,36^, the structure and precise composition of the translation initiation machinery remain unknown for any apicomplexan parasite. Here, we determined the structure of a native *T. gondii* 43S pre-initiation complex, revealing unexpected roles for the RNA helicase DDX60 and the redox-regulatory protein thioredoxin in apicomplexan translation initiation.

## Results

### Structure of a native *T. gondii* 43S translation initiation complex

Structural studies of translation initiation, including those from our laboratory, have largely relied on complexes reconstituted *in vitro* from purified components^37–46^. However, the composition of native apicomplexan initiation complexes remains poorly defined, precluding the use of a reconstitution-based approach in these organisms. Sucrose density gradient ultracentrifugation has been widely used to isolate ribosomal complexes directly from cell lysates^47–50^. Although effective for recovering abundant and stable ribosomal complexes, this approach requires substantial amounts of starting material and may fail to retain factors that associate with low affinity with the ribosome. These limitations are particularly relevant for apicomplexans, which are obligate intracellular parasites and therefore technically challenging and costly to culture at large scale.

We recently identified eIF1.2 (TGME49_286090) through a mutagenesis screen as a key regulator of translation initiation and parasite differentiation in *T. gondii*^51^. Building on this finding, we used CRISPR-Cas9 genome editing to introduce an N-terminal HA tag at the endogenous eIF1.2 locus of the genetically tractable *T. gondii* ME49Δ*ku80* strain^51^, establishing a strategy to purify native translation initiation complexes. Two days after infection of human fibroblasts, we mechanically released and isolated parasites expressing HA-tagged eIF1.2 and subsequently lysed them to generate a cell-free extract. We then affinity-purified native translation pre-initiation complexes from parasite lysates using HA-eIF1.2 as bait (Fig. 1a). Mass spectrometry (MS) analysis of the native complex identified all known eIFs, confirming that our purification strategy successfully isolated a bona fide pre-initiation complex (Fig. 1b; Extended Data Table 1).

**Figure 1:**
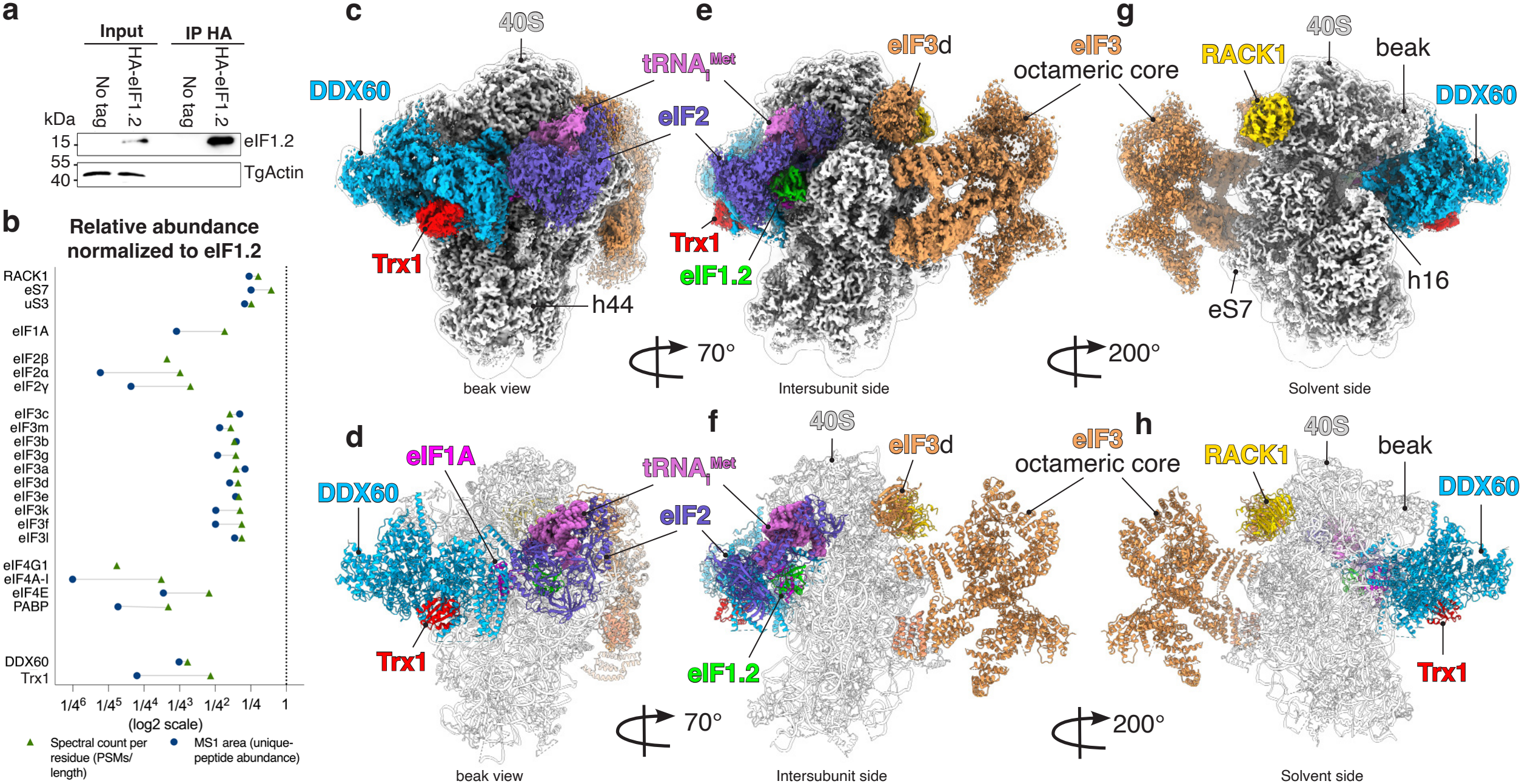
Structure of the native *T. gondii* 43S translation pre-initiation complex. **a**, Immunoblot analysis of HA-eIF1.2 affinity purification from *T. gondii* lysates. Parasites expressing untagged eIF1.2 were used as a negative control. *T. gondii* actin (TgActin) served as a loading control. **b**, Mass spectrometry analysis of proteins co-purified with HA-eIF1.2. Relative protein abundance was estimated using spectral counts normalized to protein length (green triangles) and MS1-based unique peptide abundance (blue circles), with both measurements normalized to eIF1.2. **c**-**h**, CryoEM density maps (c, e, g) and corresponding atomic models (**d**, **f**, h) of the native *T. gondii* 43S pre-initiation complex viewed from the beak (**c**, **d**), intersubunit (**e**, f) and solvent-exposed (**g**, **h**) sides of the 40S ribosomal subunit. Individual translation initiation factors, DDX60, Trx1 and initiator tRNA_i_^Met^ are coloured and labelled. The 40S ribosomal subunit is shown in grey.

To define the molecular architecture of the apicomplexan translation pre-initiation complex, we determined the structure of the native *T. gondii* 43S complexes by cryo-electron microscopy (cryoEM). Masked classification resolved two major classes of 43S particles, distinguished by the presence or absence of eIF3, at overall resolutions of 3.2 Å and 3.0 Å, respectively (Fig. 1c-h, Extended Data Fig. 1–3; Extended Data Table 2).

The high-resolution of our cryoEM map allowed us to unambiguously assign densities corresponding to the 40S ribosomal subunit and conserved translation initiation factors, including eIF1 (eIF1.2 in our *T. gondii* complex), eIF1A, the octameric core of eIF3, and the heterotrimeric eIF2 complex (α, β, and γ subunits) bound to initiator tRNA_i_^Met^ (Fig. 1c-h). Strikingly, the cryoEM map revealed a large additional density that is absent from previously reported structures of human and yeast 43S complexes. The overall architecture of this density resembled that of the RNA helicase DDX60 previously implicated in translation initiation in kinetoplastid parasites^49^. Focused classification and refinement of this region substantially improved the local resolution, enabling atomic model building and allowing us to assign a large portion of the density to the RNA helicase DDX60 (TGME49_294350) (Fig. 1d-f). These findings demonstrate that the involvement of DDX60 in translation initiation is not restricted to kinetoplastids, as we previously proposed^49^, but extends to apicomplexans. Thus, DDX60 may represent a more broadly conserved component of the translation initiation machinery in protozoan parasites.

Unexpectedly, the structure also revealed an additional density directly associated with DDX60 that has not been observed in previously characterized translation initiation complexes. The high local resolution of this region, together with mass spectrometry analysis of the purified complex, allowed us to identify this density as the redox-regulatory protein thioredoxin 1 (Trx1) (TGME49_293870) (Fig. 1c-h).

In our structure, the 40S subunit adopts an open conformation (Fig. 1), with the initiator-tRNA_i_^Met^ positioned in the P_OUT_ state and not yet fully accommodated within the ribosomal P site (Extended Data Fig. 4a). Moreover, we observe no density corresponding to mRNA, supporting the assignment of this particle as a bona fide 43S pre-initiation complex. We also identified a class of particles lacking DDX60 and thioredoxin that nevertheless adopt the same overall conformation, indicating that association of these factors does not substantially alter the global architecture of the 43S complex (Extended Data Fig. 4b–h).

A defining feature of the 43S complex is the C-terminal tail of eIF2β, which extends toward the P site and interacts with eIF1 and tRNA_i_^Met^, thereby preventing full accommodation of the initiator tRNA into the P_IN_ state^49^. Upon start-codon recognition, the C-terminal tail (CTT) of eIF2β is displaced from the P site and eIF1 is released, allowing tRNA_i_^Met^ to transition from the P_OUT_ to the P_IN_ conformation^38,40,42,52^. In our structure, the CTT of eIF2β similarly extends into the P site and interacts with both eIF1.2 and tRNA_i_^Met^ (Extended Data Fig. 4i–k), indicating that this mechanism of regulating initiator tRNA accommodation is conserved between apicomplexans and other eukaryotes.

We next asked whether DDX60 and Trx1 associate with the translation machinery in other apicomplexan parasites. To this end, we used our recently described RNA affinity purification using poly-lysine (RAPPL) method^53^ to isolate ribosomes and associated factors from late-stage asexual *P. falciparum* parasites. RAPPL purification followed by mass spectrometry identified 806 proteins in the bound fraction, including ribosomal proteins, translation elongation factors, components of the eIF3 and eIF4F complexes, and DDX60 (Extended Data Fig. 5; Extended Data Table 3). This finding suggests that DDX60 associates with the translation machinery in *P. falciparum*, consistent with a potentially conserved role in apicomplexan translation initiation. Interestingly, in *P. falciparum*, we detected Trx2 rather than Trx1 in the RAPPL-purified fraction. However, because RAPPL does not specifically enrich for translation initiation complexes, we cannot exclude the possibility that Trx1 also associates with these complexes in *P. falciparum*.

### The architecture of apicomplexan eIF3

eIF3 is a large, multisubunit complex that plays central roles throughout eukaryotic translation initiation^54^. In metazoans, eIF3 comprises 13 subunits (eIF3a-m)^17^, whereas kinetoplastids contain 12 subunits^49,55,56^ and budding yeast has a substantially reduced six-subunit complex^57^. The precise composition of eIF3 in apicomplexan parasites has not been experimentally established; however, sequence alignment analyses predict the presence of at least 12 of the 13 subunits found in metazoan eIF3, with no clear homolog of eIF3j identified. Despite this apparent conservation in subunit composition, several apicomplexan eIF3 subunits contain lineage-specific insertions and deletions (Extended Data Fig. 6). Whether these sequence differences result in a distinct architecture of the apicomplexan eIF3 complex has remained unknown.

Focused 3D classification and refinement of eIF3 yielded a cryo-EM map at an overall resolution of ∼4 Å, enabling visualization of secondary-structure elements throughout most of the eIF3 core. This level of structural detail enabled us to confidently assign individual eIF3 subunits by rigid-body fitting of AlphaFold-predicted models into the cryoEM map. We identified *T. gondii* orthologs of the six PCI (proteasome, COP9 signalosome, eIF3) domain-containing subunits eIF3a, c, e, k, l, and m, as well as the two MPN (Mpr1–Pad1 N-terminal) domain-containing subunits eIF3f and h. As in mammals^41^, this PCI/MPN octamer binds the solvent-exposed face of the 40S subunit and adopts the conserved five-lobed architecture characteristic of eIF3 and its structurally related complexes, the 26S proteasome lid and COP9 signalosome (Fig. 2a-d).

**Figure 2:**
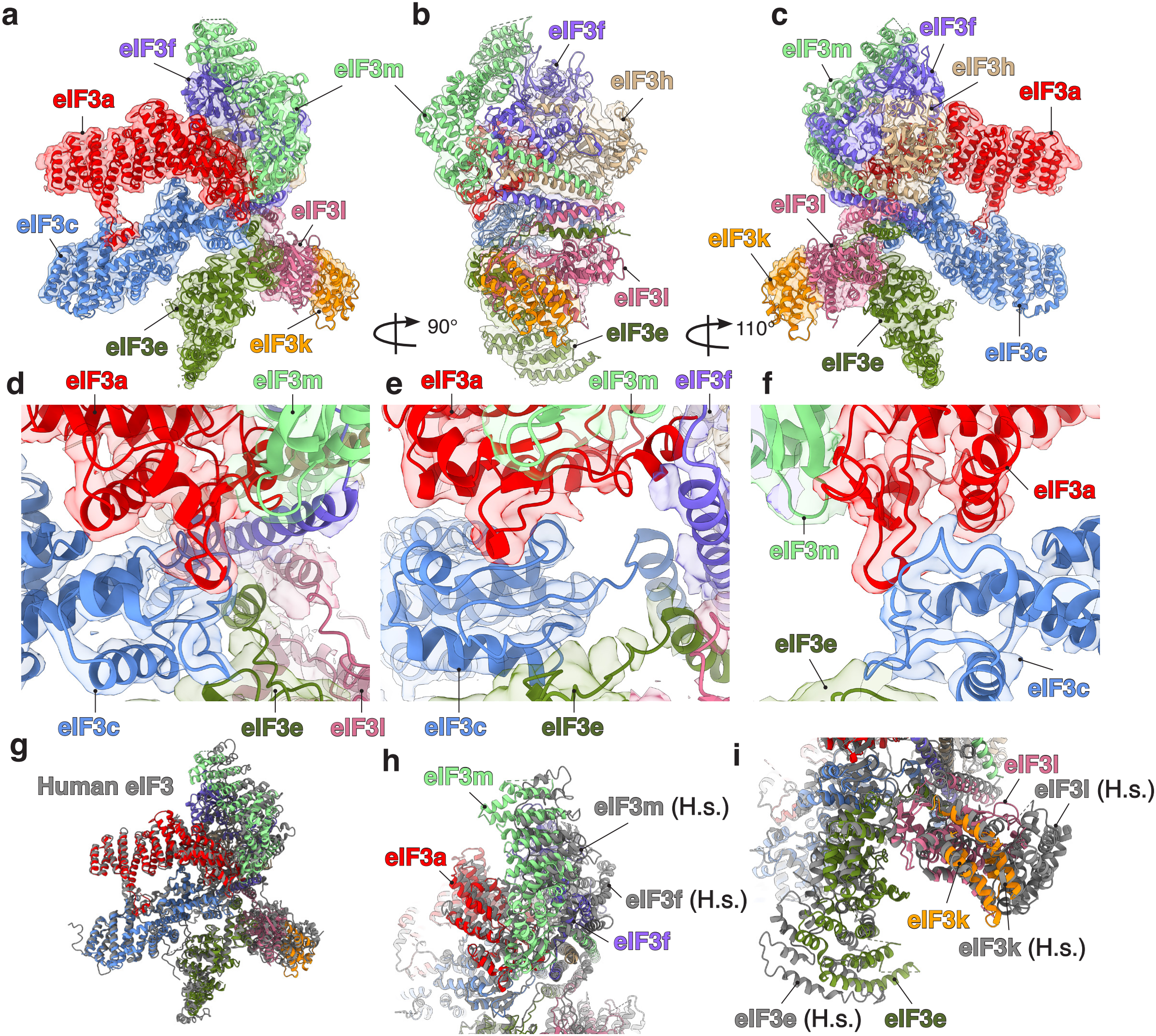
Architecture of the *T. gondii* eIF3 complex. **a**-**c**, three views of the atomic model of the *T. gondii* eIF3 octameric core fitted into the corresponding cryoEM density map. Individual eIF3 subunits are coloured and labelled. **d**-**f**, Close-up views of the interfaces between individual subunits within the eIF3 octameric core, highlighting the organization of the PCI domains and their intersubunit interactions. **g**, Structural superposition of the *T. gondii* and human eIF3 octameric cores. The *T. gondii* eIF3 subunits are coloured as in **a**-**c**, and human eIF3 is shown in grey. **h**, **i**, Close-up views of the structural differences between the *T. gondii* and human eIF3 complexes, highlighting differences in eIF3m and eIF3f (**h**) and eIF3e, eIF3k and eIF3l (**i**). H.s., *Homo sapiens*.

The octameric core is organized around two major structural elements. The first is the PCI arc, formed by the winged-helix domains of eIF3a, c, e, k, l, and m. Their β-sheets pack side by side to form a continuous, curved β-sheet that provides the principal scaffold of the complex. The PCI arc surrounds a second structural element, a central seven-helix bundle formed by the C-terminal helices of eIF3c, e, f, h, k, and l. The MPN subunits eIF3f and eIF3h form a heterodimer that is integrated into the octamer through the incorporation of helices from both subunits into this central bundle. Together, the PCI arc and seven-helix bundle establish the structural framework of the *T. gondii* eIF3 core.

The structure of the *T. gondii* 43S pre-initiation complex provides a detailed view of how the eIF3 octameric core interacts with the 40S small ribosomal subunit. Several direct contacts between eIF3 and the 40S subunit are well resolved. Specifically, eIF3a interacts with ribosomal protein eS1, whereas eIF3c contacts eS27, consistent with interactions observed in mammalian complexes.

In human and rabbit 43S complexes, eIF3a also interacts with the 18S rRNA expansion segment ES7^S^ near the mRNA exit site^37,47^. Although ES7^S^ is not resolved in our *T. gondii* reconstruction, likely reflecting conformational flexibility of this rRNA region, structural superposition with the human 43S complex places *T. gondii* ES7S next to eIF3a, suggesting that this interaction is conserved. In mammalian complexes, an RNA-binding region of eIF3c additionally contacts the 18S rRNA on the back of the 40S subunit^37,47^. Although this region is conserved in *T. gondii* eIF3c at the sequence level (Extended Data Fig. 7), neither the eIF3c RNA-binding region nor its interaction with the 18S rRNA is resolved in our reconstruction. This lack of density likely reflects increased conformational flexibility of this region in the *T. gondii* 43S complex.

In addition to the octameric core, density corresponding to eIF3d is observed near the mRNA exit channel, adjacent to RACK1. Although the local resolution of eIF3d is insufficient for detailed atomic modeling, the density supports direct interactions with ribosomal proteins eS28, uS7, and uS9. These contacts are consistent with those observed in mammalian complexes^37,38,42,47^, indicating that the overall mode of eIF3d association with the 40S subunit is conserved in *T. gondii*.

In contrast, we did not observe a well-defined density corresponding to the eIF3bgi module near the mRNA entry channel. In other eukaryotic 43S complexes, the eIF3bgi module occupies a peripheral position near the mRNA entry site and exhibits substantial conformational flexibility^37,41,43,57^. Its absence from our reconstruction is therefore consistent with the dynamic nature of this module and with previous structures of native pre-initiation complexes in which these subunits are poorly resolved or absent, likely because of conformational heterogeneity or partial dissociation during complex purification and cryoEM grid preparation.

### Structural characterization of *T. gondii* DDX60 in the 43S complex

DEAD-box RNA helicases are enzymes that use energy from ATP cleavage to unwind RNA secondary structure or remodel RNA-protein complexes. Their “motors” are formed by two similar domains, RecA1 and RecA2. In our structure, *T. gondii* DDX60 is organized around two RecA-like domains (Fig. 3g), RecA1 and RecA2, with RecA2 containing two prominent insertions that distinguish DDX60 from canonical DEAD-box helicases involved in translation initiation, such as eIF4A (DDX2) and DDX3 (Extended Data Fig. 8).

**Figure 3:**
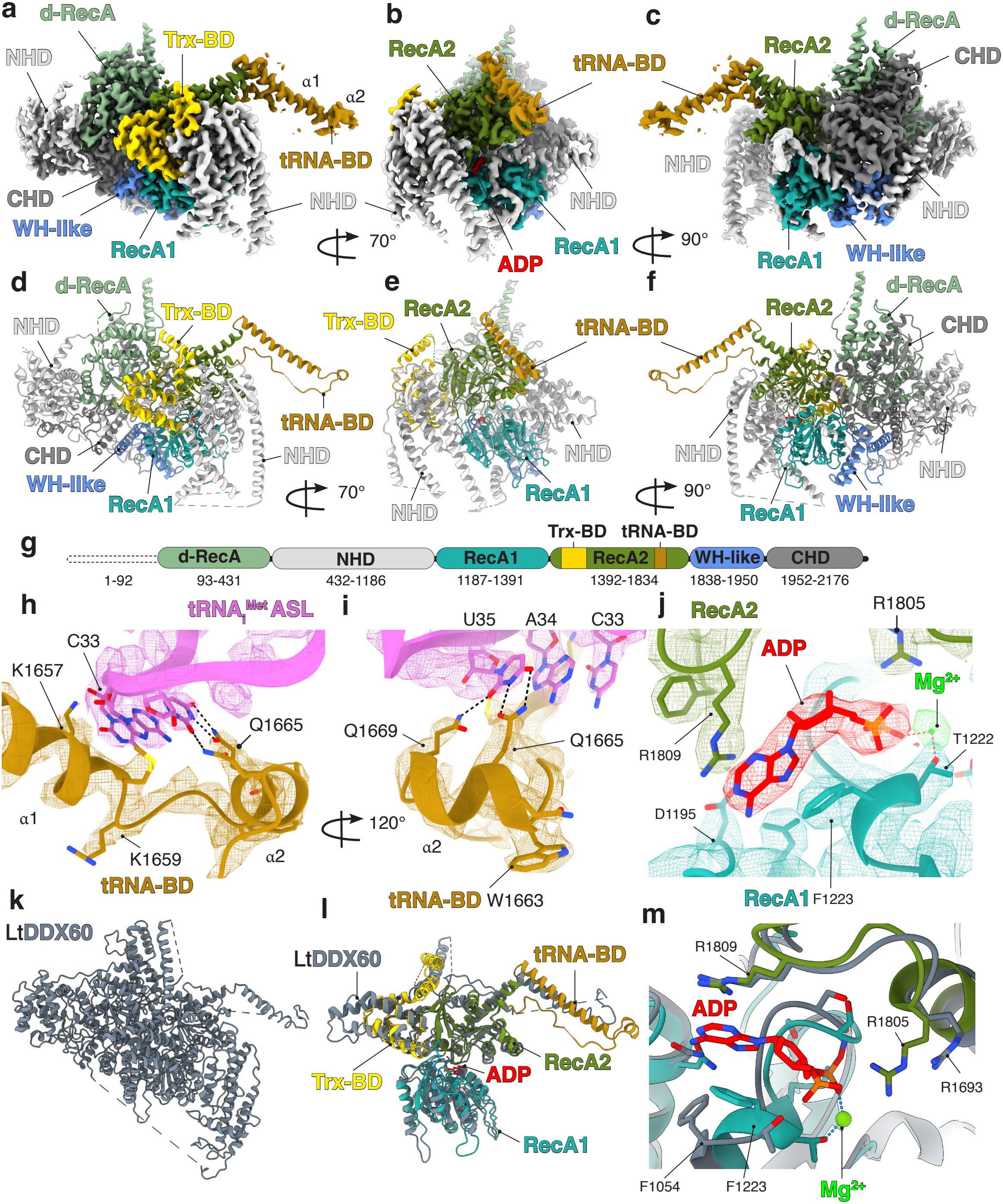
Structural organization of DDX60 and its interaction with initiator tRNA_i_^Met^. **a**-**f**, three views of the cryoEM density map (**a**-**c**) and corresponding atomic model (**d**-**f**) of *T. gondii* DDX60, with individual domains coloured and labelled. **g**, Schematic representation of the domain organization of *T. gondii* DDX60, with residue boundaries indicated. d-RecA, degenerate RecA-like domain; NHD, N-terminal helical domain; CHD, C-terminal helical domain; WH-like, winged-helix-like domain; Trx-BD, thioredoxin-binding domain; tRNA-BD, tRNA-binding domain. **h**, **i**, Close-up views of the interactions between the tRNA-BD of DDX60 and the anticodon stem-loop (ASL) of initiator tRNA_i_^Met^. Hydrogen bonds are indicated by dashed lines. **j**, Close-up view of the nucleotide-binding pocket of DDX60, showing ADP and Mg²⁺ bound between the RecA1 and RecA2 domains. **k**, Atomic model of *L. tarentolae* DDX60. **l**, Structural superposition of the helicase cores of *T. gondii* DDX60 and *L. tarentolae* DDX60 (grey), highlighting differences in the Trx-BD and tRNA-BD. **m**, Close-up view of the superposed nucleotide-binding pockets, highlighting conformational differences between the ADP-bound and nucleotide-free states of DDX60.

RecA1 (residues ∼1187-1391) is built around a seven-stranded parallel β-sheet (β1–β7) interspersed with eight α-helices. The P-loop Walker A motif (SSGKT; residues 1373–1377) is positioned at the N-terminal end of helix α2, orienting the conserved lysine side chain toward the nucleotide-binding cleft. The Walker B motif (DEIH; residues 1490–1493) immediately follows strand β6 (residues 1484–1489) and is followed by a short six-residue helix.

RecA2 is similarly organized around a seven-stranded β-sheet comprising six parallel strands and one antiparallel strand. Unlike other DDXs involved in initiation, such as eIF4A and DDX3, *T. gondii* DDX60 contains two unusually large insertions within RecA2. After the first two β-strands (residues 1551–1566), the canonical fold is interrupted by a prominent insertion comprising eight α-helices (residues 1568–1713). This region forms the main thioredoxin-binding region, and we therefore refer to it as the Trx-binding domain (Trx-BD). The canonical RecA2 fold resumes after this insertion, with residues 1718–1989 completing the RecA2 core.

RecA2 contains a second insertion (residues 1626–1696) that projects from the helicase core toward the ribosomal P site. This insertion comprises a long α-helix (residues 1628–1658), followed by a shorter helical element (residues 1663–1669) that directly contacts the anticodon stem–loop of tRNA_i_^Met^. We therefore refer to this insertion as the tRNA-binding domain (tRNA-BD). Within the P site, Q1665 and Q1669 in the tRNA-BD form hydrogen bonds with U35 of tRNA_i_^Met^, whereas K1657 from the long helix forms an additional hydrogen bond with C33. Together, these interactions clamp the anticodon stem–loop and stabilize tRNA_i_^Met^ in the P_OUT_ conformation.

We previously observed a corresponding tRNA-BD insertion in *T. cruzi* DDX60. However, the lower local resolution of that structure precluded a molecular description of its interactions with tRNA_i_^Met^. The higher-resolution *T. gondii* structure presented here defines these contacts and identifies the residues that recognize the tRNA_i_^Met^ anticodon stem–loop. Notably, Q1665 is highly conserved across apicomplexan and kinetoplastid parasites, whereas Q1669 lies within an apicomplexan-specific insertion, suggesting a combination of conserved and lineage-specific mechanisms of tRNA_i_^Met^ recognition.

*T. gondii* DDX60 contains an N-terminal RecA-like domain (residues 93-431) (Fig. 3a-g). However, its seven β-strands deviate markedly from the planar arrangement characteristic of canonical RecA domains and instead adopt a barrel-like architecture. Given this structural divergence and the absence of a complementary RecA domain required to form a canonical helicase cassette, we refer to this domain as the degenerate RecA-like domain (d-RecA) (Fig. 3a-g).

In our structure, DDX60 is bound to ADP·Mg²⁺ and adopts a closed conformation, consistent with a post-hydrolysis state (Fig. 3j). This conformation suggests that, as previously reported for mammalian DHX29^23^, association with the 43S pre-initiation complex may be sufficient to stimulate the ATPase activity of DDX60.

### Structural differences between apicomplexan and kinetoplastid DDX60

We previously determined the cryoEM structure of the *T. cruzi* 43S pre-initiation complex and identified DDX60 as a component of the kinetoplastid translation initiation machinery^49^. Although we did not investigate its role in translation initiation or parasite biology, our reconstruction established its precise binding site within the *T. cruzi* 43S complex and provided a structural framework for investigating its evolutionary conservation. To compare the architecture of DDX60 and its interactions with the 43S complex across apicomplexan and kinetoplastid parasites, we determined a new cryoEM structure of the *Leishmania tarentolae* 43S complex at an overall resolution of 3.1 Å (Fig. 3k-m; Extended Data Fig. 9). These structures allowed us to examine the extent to which evolutionarily distant parasites preserve the structural features of DDX60 and identify regions that may contribute to lineage-specific functions.

TcDDX60 and *T. gondii* DDX60 (TgDDX60) have molecular masses of 246 and 273 kDa, respectively. Pairwise sequence alignment revealed 39.8% amino acid identity across regions covering 27% of the query sequence (BLAST E-value = 9 × 10^−40^), highlighting substantial sequence divergence between the two orthologues. Despite this divergence, structural superposition revealed a similar overall architecture (r.m.s.d. of 4.3 Å), with a highly conserved catalytic core containing the key motifs required for ATP binding and hydrolysis (Fig. 3l-m). Notably, amino acid identity increased to 77% among residues within 10 Å of the bound ADP, indicating strong evolutionary constraints on the nucleotide-binding pocket and the catalytic machinery. This conservation suggests that both orthologues retain a similar ATP-dependent mechanism despite extensive divergence across the remainder of the protein.

Comparison of the ADP·Mg²⁺-bound TgDDX60 structure with nucleotide-free TcDDX60 provides insights into the conformational changes associated with nucleotide binding. The RecA1 domain adopts a similar conformation in both structures, including the nucleotide-stacking phenylalanine (F1223/F1054) and motif I, suggesting that RecA1 provides a preorganized platform for nucleotide recognition. By contrast, the RecA2 domain differs in the positioning of the catalytic arginine finger. In DExD/H-box helicases, this conserved arginine interacts with the nucleotide phosphates and contributes to transition-state stabilization during ATP hydrolysis. In TgDDX60, R1805 projects into the catalytic cleft towards the nucleotide phosphates and Mg²⁺, whereas the corresponding residue in nucleotide-free TcDDX60 (R1693) is displaced away from the active site. These differences are consistent with a model in which nucleotide binding promotes closure of RecA2 towards RecA1, positioning the arginine finger for catalysis. Thus, the ADP·Mg²⁺-bound TgDDX60 and nucleotide-free TcDDX60 structures may represent distinct conformational states of the ATPase cycle, corresponding to closed, post-hydrolysis and apo states, respectively.

In contrast to the conserved catalytic core, the peripheral domains, particularly the winged-helix linker, NHD and CHD, exhibit substantial sequence and structural divergence, suggesting that these regions may contribute to species-specific interactions or regulatory functions. Consistent with this possibility, the Trx1-binding interface identified in TgDDX60 is not conserved in TcDDX60, which lacks both the target cysteine and a key aromatic residue implicated in Trx1 recognition. These differences suggest that Trx1-mediated regulation of DDX60 may represent a lineage-specific adaptation rather than a universally conserved feature of this helicase.

Together, our findings establish DDX60 as a conserved component of the 43S pre-initiation complex across evolutionarily distant eukaryotic parasites and reveal a striking contrast between its highly conserved catalytic machinery and structurally divergent peripheral domains. This modular organization suggests that DDX60 has maintained its core biochemical function throughout parasite evolution while acquiring distinct structural features that may enable lineage-specific regulation of translation initiation.

### Thioredoxin binds the RecA2 domain of DDX60

A further distinguishing feature of the *T. gondii* 43S pre-initiation complex is the presence of Trx1, which, to our knowledge, has not previously been identified as a component of a eukaryotic translation complex in any organism. Trx is a small, evolutionarily conserved oxidoreductase that maintains cellular redox homeostasis^58^. Within the 43S complex, Trx1 binds DDX60 primarily through the Trx-BD (RecA2), with an additional interface formed with RecA1 (Fig. 4a-d). At the RecA1 interface, Arg1183 and His1385 of DDX60 interact with the acidic Trx1 residues Asp65 and Glu71, respectively.

**Figure 4:**
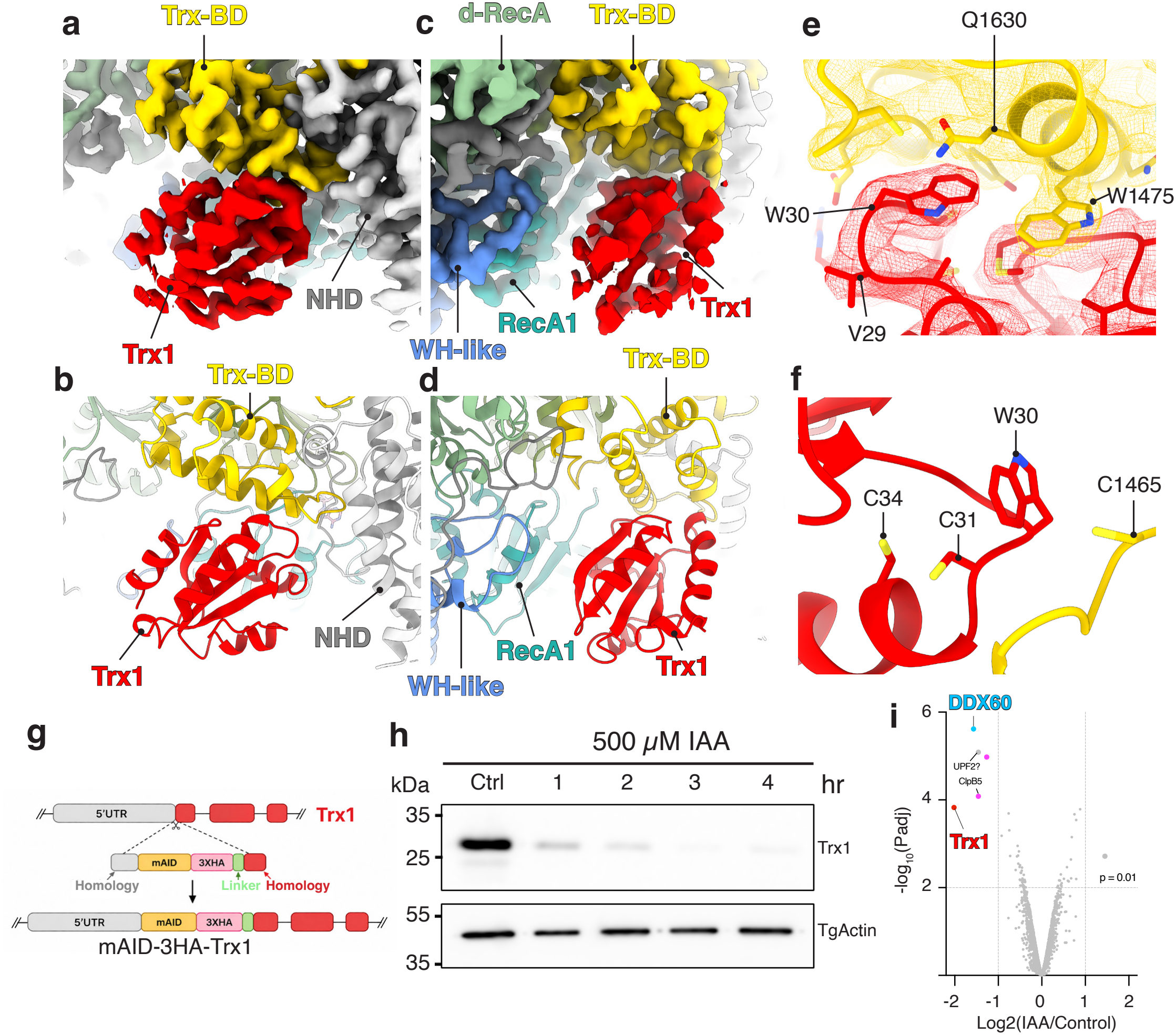
Thioredoxin 1 associates with DDX60 and contributes to its stability. **a**-**d**, Two views of the cryoEM density map (**a**, **c**) and corresponding atomic model (**b**, **d**) of Trx1 bound to DDX60. Trx1 is shown in red, and individual domains of DDX60 are coloured as in Fig. 3. **e**, Close-up view of the interface between Trx1 and the Trx-BD of DDX60, showing selected interacting residues fitted into the corresponding cryoEM density map. **f**, Close-up view of the Trx1 active-site region, highlighting the proximity of DDX60 Cys1465 to the catalytic cysteine (Cys31) of Trx1. **g**, Schematic representation of the strategy used to generate the conditional Trx1 knockdown strain by endogenous N-terminal tagging with a mini-auxin-inducible degron (mAID) and a triple haemagglutinin (3×HA) epitope. **h**, Immunoblot analysis of Trx1 depletion following treatment with 500 µM indole-3-acetic acid (IAA) for the indicated times. TgActin served as a loading control. **i**, Volcano plot of TMT-based quantitative proteomic analysis following Trx1 depletion. Selected differentially abundant proteins, including Trx1 and DDX60, are labelled. The horizontal dashed line indicates an adjusted P value of 0.01.

Notably, Trx1 binds DDX60 through its canonical substrate-recognition surface, centred on the WCGPC active-site loop (Fig. 4e). A DDX60 segment spanning Phe1460-Cys1465 adopts an extended conformation across the Trx active-site loop, forming backbone interactions with Gly32 and positioning its aromatic residues against Trp30 and Pro33. This binding mode closely resembles that observed in structures of Trx bound to protein substrates, including BASI, and to target peptides derived from NF-κB and Ref-1^59–61^. Although structural or biochemical evidence for an interaction between Trx and a DDX-family helicase has not previously been reported, AlphaFold^62^ predicts the *T. gondii* Trx1-DDX60 interface with remarkable accuracy, closely recapitulating the interaction observed in our cryoEM structure (Extended Data Fig. 10). This predictive accuracy is consistent with Trx1 engaging DDX60 through its canonical substrate-recognition mode, suggesting that the interaction exploits conserved molecular principles of Trx-substrate recognition rather than a specialized interface unique to the translation machinery.

A previous MS study identified 637 S-nitrosylated proteins in *T. gondii*^63^, including DDX60, with Cys1068 and Cys1465 identified as sites of S-nitrosylation. Thioredoxins can modulate protein S-nitrosylation through denitrosylation^64^ and, in some contexts, transnitrosylation reactions^65,66^. In our structure, DDX60 Cys1465 lies at the center of the Trx1 interface and is the only DDX60 cysteine positioned near the Trx1 active site. Cys1465 and the catalytic Cys31 of Trx1 are oriented towards each other but are not sufficiently close to form a covalent intermediate (Fig. 4f). Together with the previously reported S-nitrosylation of Cys1465^63^, this structural arrangement raises the possibility that Trx1 participates in the redox regulation of DDX60, although the biochemical basis and functional relevance of such regulation remain to be established.

The interaction of Trx1 with the DDX60 helicase core raises the possibility that, beyond its established redox activity, Trx1 may also have a structural role in stabilizing DDX60. To investigate this possibility, we generated a conditional-knockdown strain by endogenously tagging the N terminus of *Trx1* with a mAID and a triple haemagglutinin (3×HA) epitope in a TIR1-expressing ME49Δ*ku80* background^67^ (Fig. 4g). Treatment with indole-3-acetic acid (IAA) resulted in near-complete depletion of Trx1 within three hours, as determined by western blotting (Fig. 4h). Tandem Mass Tag (TMT) quantitative MS confirmed Trx1 depletion but revealed no major remodeling of the cellular proteome (Fig. 4i). Notably, DDX60 was the protein most strongly affected by Trx1 depletion after Trx1 itself. Together with the extensive Trx1-DDX60 interface observed in our structure (Fig. 4a-d), these findings suggest that Trx1 may contribute to DDX60 stability, independently of, or in addition to, its canonical redox activity.

Two additional proteins, ClpB5 (TGME49_202580) and a cytidine deaminase (TGME49_239630), were downregulated following Trx1 depletion (Fig. 4i), suggesting that they may represent additional targets of Trx1-mediated regulation.

A recent study demonstrated that deletion of Trx1 impairs parasite invasion, replication and egress^68^, highlighting its importance in *T. gondii* biology. Our findings identify Trx1 as a previously unrecognized component of the translation pre-initiation machinery and suggest an additional role in regulating DDX60 stability and potentially its activity. The positioning of DDX60 Cys1465 near the Trx1 catalytic site, together with the marked reduction in DDX60 abundance following Trx1 depletion, raises the possibility that Trx1 regulates DDX60 through both redox-dependent and structural mechanisms. Although the contribution of the Trx1-DDX60 interaction to the reported parasite phenotypes remains to be established, our findings suggest a previously unrecognized link between cellular redox homeostasis and translation initiation in *T. gondii*.

### DDX60 is essential for parasite replication

To investigate the role of DDX60 in *T. gondii* replication, we generated a conditional-knockdown strain by endogenously tagging the N terminus of DDX60 with a mAID and a triple haemagglutinin (3×HA) epitope in a TIR1-expressing ME49Δ*ku80* background^67^ (Fig. 5a). Immunoblotting confirmed rapid depletion of mAID–3×HA–DDX60 following treatment with 500 μM IAA, with protein levels decreasing by more than 90% within 120 min (Fig. 5b,c).

**Figure 5:**
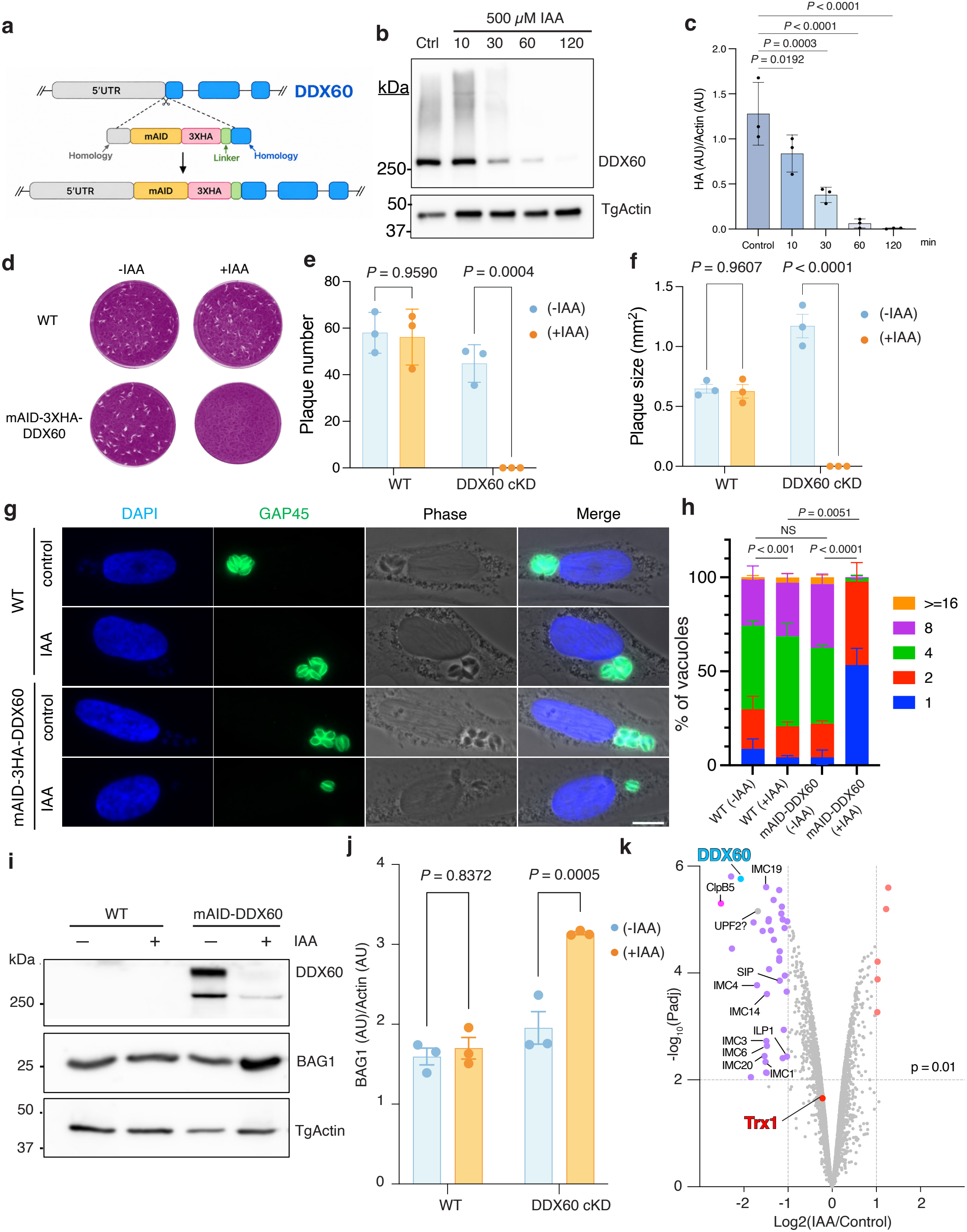
DDX60 is essential for parasite replication and maintenance of proteome homeostasis. **a**, Schematic representation of the strategy used to generate the conditional DDX60 knockdown (cKD) strain by endogenous N-terminal tagging with mAID and a 3×HA epitope. **b**, Immunoblot analysis of DDX60 depletion following treatment with 500 µM IAA for the indicated times. TgActin served as a loading control. **c**, Quantification of DDX60 abundance relative to TgActin from immunoblots as shown in **b**. **d**, Representative images of plaque assays performed with wild-type (WT) and DDX60 cKD parasites cultured for 10 days in the presence or absence of 500 µM IAA. **e**, **f**, Quantification of plaque number (**e**) and plaque size (**f**) from assays as shown in **d**. **g**, Representative immunofluorescence microscopy images of intracellular WT and DDX60 cKD parasites cultured in the presence or absence of IAA. Parasites were stained with antibodies against GAP45 (green), and nuclear DNA was stained with DAPI (blue). Corresponding phase-contrast and merged images are shown. h, Quantification of intracellular parasite replication, expressed as the percentage of parasitophorous vacuoles containing the indicated numbers of parasites. **i**, Immunoblot analysis of DDX60 and the bradyzoite-associated marker BAG1 in WT and DDX60 cKD parasites cultured under alkaline stress conditions for 7 days in the presence or absence of IAA. TgActin served as a loading control. **j**, Quantification of BAG1 abundance relative to TgActin from immunoblots as shown in **i**. **k**, Volcano plot of TMT-based quantitative proteomic analysis following 15 h of DDX60 depletion. Selected differentially abundant proteins, including components of the inner membrane complex (IMC), are labelled. The horizontal dashed line indicates an adjusted P value of 0.01. AU, arbitrary units; NS, not significant.

We first assessed the requirement for DDX60 in parasite propagation using plaque assays. Parasites were allowed to invade human foreskin fibroblast (HFF) monolayers for 4 h before treatment with 500 μM IAA or vehicle, followed by 10 days of uninterrupted culture. DDX60 depletion completely abolished plaque formation (Fig. 5d-f), demonstrating that DDX60 is essential for parasite propagation during the lytic cycle.

To determine whether this defect resulted from impaired intracellular replication, we allowed parasites to invade HFF monolayers for 2 h before treatment with IAA or vehicle for an additional 24 h. Immunofluorescence microscopy using antibodies against GAP45 to delineate individual parasites revealed that DDX60-depleted parasites established intracellular vacuoles but exhibited markedly impaired replication compared with vehicle-treated controls (Fig. 5g). Consistent with this defect, DDX60 depletion increased the proportion of parasitophorous vacuoles containing a single parasite while reducing the proportion containing multiple parasites (Fig. 5g-h). These findings establish that DDX60 is required for efficient intracellular replication.

We next investigated whether prolonged DDX60 depletion irreversibly compromised parasite viability. Continuous exposure to 500 μM IAA for 7 days prevented plaque formation, whereas vehicle-treated parasites formed robust plaques (Extended Data Fig. 11). However, parasites maintained in IAA for 3 weeks recovered their capacity to form plaques following extensive washing and 10 days of culture in IAA-free medium, indicating that the growth defect was reversible. Remarkably, parasites exposed to IAA for 6 weeks also retained some capacity to recover, with two of three biological replicates producing a small number of plaques after IAA removal (Extended Data Fig. 11). Although this variability may reflect differences in IAA removal, a progressive decline in parasite viability during prolonged DDX60 depletion cannot be excluded. Together, these results demonstrate that DDX60 is essential for efficient *T. gondii* replication but that parasites can survive prolonged depletion and resume proliferation following IAA withdrawal. This phenotype is consistent with a reversible arrest of parasite growth rather than an irreversible loss of viability under these culture conditions. A similar phenotype has been reported following depletion of the essential ribosomal protein RPS13, which arrests parasite replication without causing rapid loss of viability *in vitro*^69^. However, RPS13 depletion is lethal *in vivo*^69^, raising the possibility that DDX60 depletion may similarly compromise parasite survival during infection.

### DDX60 depletion increases BAG1 expression under alkaline stress conditions

Given the proximity of DDX60 to eIF1.2 within the 43S translation pre-initiation complex and the previously reported role of eIF1.2 in *T. gondii* differentiation^51^, we next investigated whether DDX60 depletion affects expression of the bradyzoite-associated marker BAG1 under alkaline stress conditions. mAID-3×HA-DDX60 parasites were cultured in alkaline medium for 7 days in the presence of vehicle or IAA to induce DDX60 depletion. Phase-contrast microscopy revealed no obvious morphological differences between DDX60-depleted parasites and vehicle-treated controls. However, immunoblotting revealed significantly higher BAG1 abundance in DDX60-depleted parasites than in wild-type controls (Fig. 5i-j). These findings suggest that DDX60 depletion enhances the bradyzoite-associated response to alkaline stress, potentially linking DDX60 function to the regulation of parasite differentiation.

### Prolonged DDX60 depletion selectively alters the steady-state proteome

To investigate the effects of sustained DDX60 depletion on steady-state protein abundance, we performed TMT-18 quantitative proteomics following 15 h of IAA treatment. In parallel, we analyzed the parental TIR1 strain to control for nonspecific effects of IAA treatment. DDX60 depletion resulted in a greater number of proteins with reduced rather than increased abundance (Fig. 5k). Notably, many of the downregulated proteins were associated with the parasite pellicle and cytoskeletal architecture, including several inner membrane complex (IMC) proteins (IMC1, IMC3, IMC4, IMC6, IMC14, IMC19 and IMC20) and IMC-localizing protein 1 (ILP1). By contrast, relatively few proteins showed increased abundance following DDX60 depletion.

To assess whether these changes were specific to DDX60 depletion, we compared the proteomic profiles of DDX60– and Trx1-depleted parasites. Trx1 depletion caused relatively few changes in protein abundance, with most proteins affected by DDX60 depletion remaining unchanged (Fig. 4i). However, ClpB5 (TGME49_202580) was downregulated following depletion of either protein, suggesting a potential shared downstream effect. Together, these results indicate that DDX60 depletion induces extensive proteomic changes, particularly affecting proteins associated with the IMC and parasite cytoskeleton, that are not observed following Trx1 depletion or attributable to IAA treatment alone.

### DDX60 depletion leads to ribosome accumulation at translation initiation start sites

To understand the role of DDX60 in translation initiation in *T. gondii*, we performed ribosome profiling (Ribo-seq) of parasites following 2 hours of DDX60 depletion. Ribosome-protected fragments peaked at 28-29 nt with similar length distributions in control and DDX60-depleted parasites and showed pronounced three-nucleotide periodicity within coding sequences (CDSs), allowing us to determine ribosome positions at codon resolution (Extended Data Fig. 12a-c).

Metagene analysis revealed a pronounced accumulation of ribosomes at annotated AUG start codons following DDX60 depletion (Fig. 6a), whereas ribosome occupancy at stop codons was not increased (Fig. 6b). Footprints were strongly enriched within CDSs relative to untranslated regions, and DDX60 depletion increased ribosome occupancy in the early CDS and in 5′ untranslated regions (5′UTRs) (Fig. 6c). Averaged across transcripts and relative to each transcript’s CDS body, ribosome density increased 1.40-fold in 5′UTRs (P = 0.026), 1.79-fold at start codons (P = 0.022) and 1.44-fold over codons 2–10 (P = 0.016), was slightly reduced at stop codons (0.82-fold, P = 0.036) and was unchanged in 3′UTRs (0.85-fold, P = 0.36) (Fig. 6d). The increase over codons 2–10 was largely in frame with the main ORF (57% of the increase, compared with 32% expected for randomly positioned footprints) and was not explained by initiation at downstream AUGs (Extended Data Fig. 12d, e), indicating that it arises from ribosomes that initiated at the main start codon, possibly including some that slid downstream after lysis because of incomplete arrest by CHX.

**Figure 6:**
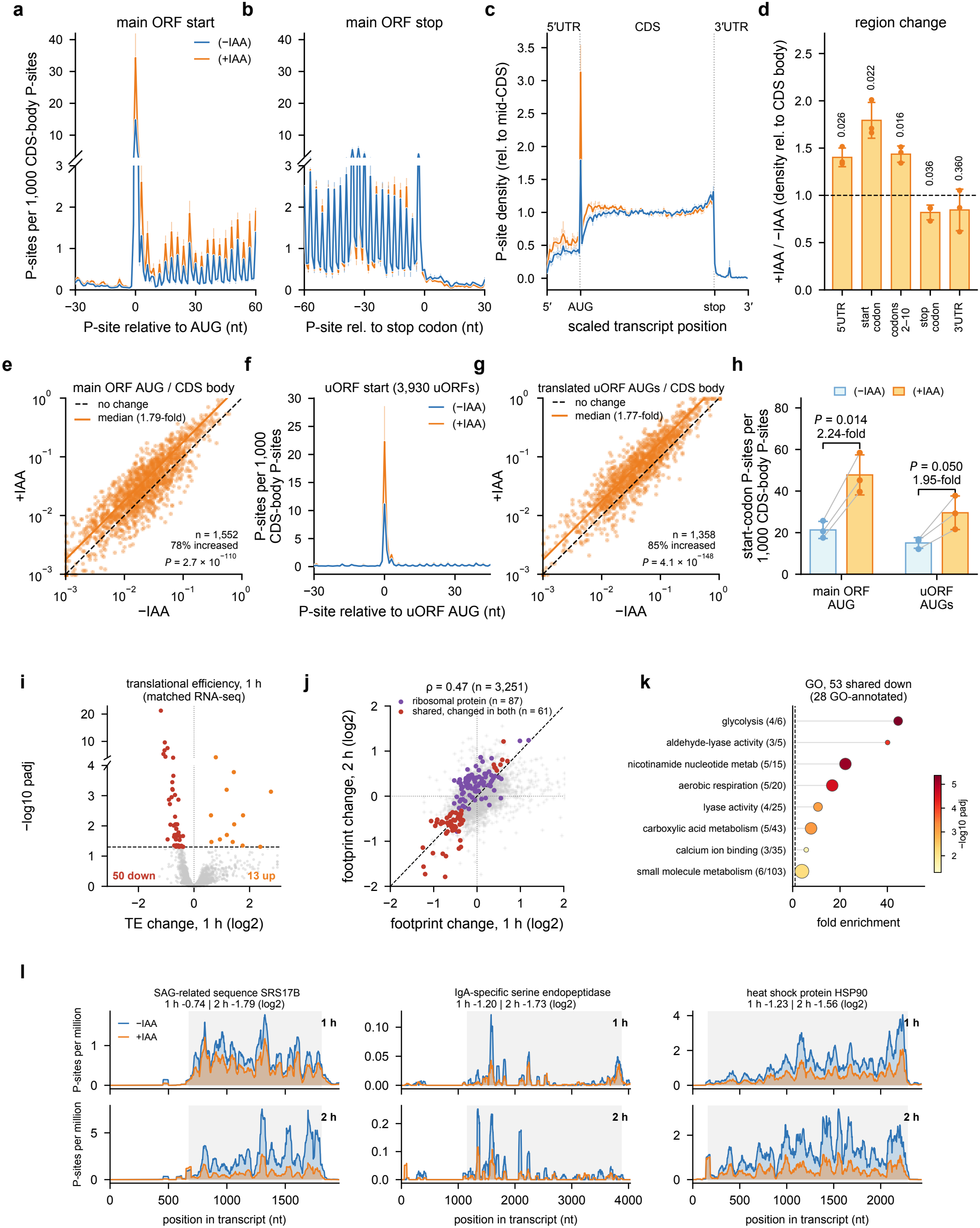
Ribosome occupancy at translation initiation sites following DDX60 depletion. **a**, **b**, Metagene profiles of P-site density around main ORF start (**a**) and stop (**b**) codons per 1,000 CDS-body P-sites. The y axis in a is broken at 3. **c**, Length-scaled metagene profiles across the 5′UTR, CDS and 3′UTR, normalized to each transcript’s CDS-body density (n = 1,568 transcripts). Dashed lines indicate start and stop codons. **d**, Fold changes in regional ribosome density relative to the CDS body following DDX60 depletion (+IAA/−IAA) for transcripts in **c**. Numbers above bars indicate P values (paired t-test); dashed line, no change. **e**, Main ORF start-codon occupancy per transcript in control and DDX60-depleted parasites (n = 1,552 transcripts). Dashed line, no change; solid line, median ratio. Points exceeding axis limits are plotted at the borders. Inset indicates transcript number, proportion with increased occupancy and P value (Wilcoxon signed-rank test). **f**, As in a, but for translated uORF start codons (n = 3,930 uORFs in 1,629 mRNAs). **g**, As in **e**, but for uORF start-codon occupancy summed per mRNA (n = 1,358 mRNAs). **h**, Start-codon P-sites per 1,000 CDS-body P-sites for individual libraries. Fold changes and P values (paired t-test) are indicated above each comparison. Lines connect batch-matched samples. **i**, Changes in translation efficiency following 1 h of DDX60 depletion (n = 4 batch-matched pairs). Red and orange indicate significant decreases and increases, respectively (adjusted P < 0.05). Dashed line, significance threshold; corner labels, transcript numbers. Log₂ fold changes are clipped at ±3, and the y axis is broken at 4. **j**, Comparison of ribosome footprint changes between experiments for 3,251 transcripts. Purple, ribosomal protein mRNAs; red, transcripts significantly affected in the same direction in both experiments; ρ, Spearman correlation coefficient. Log₂ fold changes are clipped at ±2. **k**, GO terms enriched among transcripts with reduced footprints in both experiments (hypergeometric test with Benjamini–Hochberg correction). Parentheses, hit genes/annotated genes; dot size, number of hit genes; colour, −log₁₀(adjusted P value). **l**, P-site coverage of three representative transcripts with reduced footprints in both experiments, per million transcript-assigned P-sites. Shading indicates annotated CDSs. Gene names and footprint log₂ fold changes are indicated above each profile. a–h, Data from 2 h of DDX60 depletion (mean ± s.d., where applicable; n = 3 batch-matched pairs of biologically independent samples). **I**-**l**, Data from 1 h (n = 4 pairs) and 2 h (n = 3 pairs) of depletion, as indicated. All statistical tests are two-sided. See Methods for transcript selection, normalisation and statistical analyses.

To determine whether ribosome accumulation at start codons is a general feature of DDX60 depletion or is restricted to a subset of mRNAs, we compared start-codon occupancy relative to the CDS body for individual transcripts. DDX60 depletion did not affect a discrete subset of mRNAs. Instead, the entire distribution shifted towards higher start-codon occupancy: 78% of the 1,552 transcripts analyzed showed increased relative start-codon occupancy, with a median increase of 1.79-fold (P = 2.7 × 10^−110^, Wilcoxon signed-rank test; Fig. 6e). Consistent with a transcriptome-wide effect, features of individual mRNAs explained little of the variation between transcripts: 5′UTR, CDS and 3′UTR length, the numbers of upstream AUGs and uORFs, start-codon context, downstream AUGs, GC content, predicted RNA secondary structure, N-terminal amino-acid composition and signal peptides together accounted for only 11% of the variance in start-codon accumulation (Extended Data Fig. 12f). The strongest associations were with shorter 5′UTRs (partial Spearman ρ = −0.15) and with less structured start-codon regions (ρ = +0.16), whereas the numbers of upstream AUGs and uORFs added little once 5′UTR length was accounted for, and start-codon context, downstream AUGs and N-terminal features showed no association. No Gene Ontology term was enriched among the mRNAs with the strongest accumulation (0 of 352 terms at padj < 0.05; Extended Data Fig. 12g), indicating that ribosome accumulation at start codons is not restricted to a particular functional class of transcripts.

Because DDX60 depletion also increased ribosome occupancy in 5′UTRs, we asked whether start codons of upstream open reading frames (uORFs) were similarly affected. We identified 3,930 translated uORFs in 1,629 mRNAs, based on footprint coverage and reading-frame periodicity in pooled control and DDX60-depleted libraries. Ribosomes accumulated at uORF start codons upon DDX60 depletion (Fig. 6f): uORF start-codon occupancy relative to the main CDS body increased in 85% of 1,358 transcripts with translated uORFs, with a median increase of 1.77-fold (P = 4.1 × 10^−148^; Fig. 6g). Overall, start-codon occupancy increased 2.24-fold at main ORFs (P = 0.014) and 1.95-fold at uORFs (P = 0.050) (Fig. 6h), and the ratio of uORF to main-ORF start-codon occupancy within the same mRNAs remained unchanged (0.98-fold, P = 0.74). Initiation at upstream AUGs accounted for most of the increase in 5′UTR occupancy: ribosomes positioned on upstream AUGs, which make up only 2% of 5′UTR positions, contributed 58% of the additional 5′UTR footprints (1.70-fold, P = 0.013) and ribosomes within ORFs initiated at upstream AUGs a further 22%, whereas footprints outside any AUG-initiated ORF contributed only 20%, less than expected from their share of 5′UTR positions (52%) (Extended Data Fig. 12h, i).

Together, these results suggest that DDX60 facilitates the progression of ribosomes through the initial stages of translation at both main ORF and uORF start codons. Its depletion leads to increased relative ribosome occupancy at start codons and within early coding sequences, consistent with impaired progression from translation initiation to productive elongation. This is likely the underlying cause of the requirement of DDX60 for global mRNA translation, parasite growth and proliferation.

### DDX60 preferentially supports the translation of proteins involved in parasite virulence and metabolism

Next, we wanted to determine the impact of altered ribosome dynamics for the translation of individual mRNAs. To this end we performed ribosome profiling at an earlier timepoint after DDX60 depletion (1 h), with cycloheximide added only upon parasite lysis rather than during harvest. These changes were made to ensure that indirect effects and ribosome accumulation due to CHX-mediated stalling do not skew the results. This ribosome profiling experiment also produced footprints of the characteristic length and with clear three-nucleotide periodicity within CDSs (Extended Data Fig. 12k-m). As expected, initiating ribosomes had slightly run off during harvest, illustrating the trade-off of omitting cycloheximide at that step (Extended Data Fig. 12n).

Analysis of changes in translational efficiency revealed that depletion of DDX60 for 1 h significantly reduced the TE of 50 mRNAs and increased that of 13 (Fig. 6i). To establish which of these changes were reproducible, we compared ribosome-footprint changes between the two experiments directly. The experiments agreed (Spearman ρ = 0.47) and, strikingly, shared a set of 53 mRNAs with reduced ribosome footprints (P = 5 × 10⁻²⁸, hypergeometric test) and only 8 with increased footprints, whereas ribosomal protein mRNAs gained footprints exclusively at the later timepoint (Fig. 6j). The shared downregulated set was enriched for central metabolic functions, most strongly glycolysis (4 of 6 annotated genes, 45-fold enrichment, padj < 0.001), aldehyde-lyase activity, nicotinamide nucleotide metabolism and aerobic respiration (Fig. 6k). It further contained numerous virulence factors, including four dense granule proteins (GRA5, GRA12D, GRA30, GRA35), the microneme protein MIC12, the rhoptry protein toxofilin, actin (ACT1), the calcium-dependent protein kinase CDPK1, and the apical ring protein RNG1. Other enriched proteins included four SAG-related surface antigens (SRS17B, SRS51, SRS52A, SRS34A), a putative IgA-specific serine endopeptidase, and heat shock protein HSP90. For individual targets, ribosome coverage was reduced uniformly along the transcript in both experiments rather than at any particular position (Fig. 6l).

### Pulsed SILAC reveals selective impairment of protein synthesis following DDX60 depletion

Having established that DDX60 depletion leads to widespread ribosome accumulation at translation initiation sites and further reduces translation of a subset of mRNAs, we next sought to determine the functional consequences of these changes in ribosome dynamics for protein synthesis. To this end, we combined pulsed stable isotope labeling by amino acids in cell culture (pSILAC) with tandem mass tag (TMT)-based quantitative proteomics to quantify newly synthesized proteins following acute DDX60 depletion. Parasites were treated with IAA for 1 h prior to metabolic labeling and subsequently cultured for an additional 6 h in medium containing heavy arginine and lysine in the continued presence of IAA, so that the measurement integrates protein output over the 1–7 h window after depletion. Acute depletion of DDX60 nearly halved the rate of protein synthesis. Because the newly made (heavy) and pre-existing (light) proteins are measured within the same sample, their ratio reports bulk synthesis independently of any between-sample normalization: in control parasites the median protein carried 18.4% of its signal in the newly made fraction after 6 h of labeling, against 10.9% upon DDX60 depletion (Fig. 7a). Consistently, of the 2,465 proteins quantified in the heavy channel, 90% showed reduced synthesis upon depletion and 688 were reduced at least two-fold at P < 0.05 whereas only 3 were increased (Fig. 7b). DDX60 is therefore required for bulk protein synthesis, and its loss lowers global output within hours. Against this global reduction we asked which mRNAs lose protein output beyond the proteome-wide effect. Proteins encoded by the 53 mRNAs with reduced ribosome footprints in both ribosome-profiling experiments were reduced further than the proteome as a whole (median log₂FC −1.34 versus −0.80 for all quantified proteins, P = 5 × 10⁻⁵; Fig. 7b–d). Among them were HSP90, TrpRS2, polyadenylate-binding protein and an isoleucyl-tRNA synthetase family protein. Systematically, mRNAs with reduced TE at 1 h were enriched two-fold among the proteins with reduced synthesis (14 of 26 quantified, P = 0.003); mRNAs with reduced footprints in both experiments were enriched to a similar degree (1.6-fold, P = 0.02). Similarly, mRNAs that accumulate ribosomes at their start codon behave in the same way: the 127 mRNAs with a significant increase in start-codon occupancy encode proteins whose synthesis is reduced to the same degree as that of the footprint-downregulated set (median log₂FC −1.24 versus −1.34; Fig. 7c, d), while mRNAs that were tested for accumulation but did not accumulate are indistinguishable from the proteome as a whole. To determine whether DDX60 depletion preferentially affects the synthesis of proteins associated with specific biological processes, we performed GO enrichment analysis of proteins exhibiting significantly reduced synthesis (log₂FC ≤ −1, P < 0.05). The most significantly enriched biological processes were associated with protein biosynthesis (1.7-fold, padj = 5 × 10⁻⁵), cytoplasmic translation and tRNA aminoacylation (2.3-fold), together with processes of cellular metabolism, including glucose metabolism (2.8-fold, padj = 7 × 10⁻⁴), gluconeogenesis, glycolysis, pyruvate metabolism (Extended Data Fig. 13). This signature is shared with ribosome profiling: 35 of the 54 GO terms enriched among the 53 shared Ribo-seq targets are also enriched among the proteins with reduced synthesis (Fig. 6k). Taken together, DDX60 loss lowers protein output globally through its inhibition of translation initiation.

**Figure 7:**
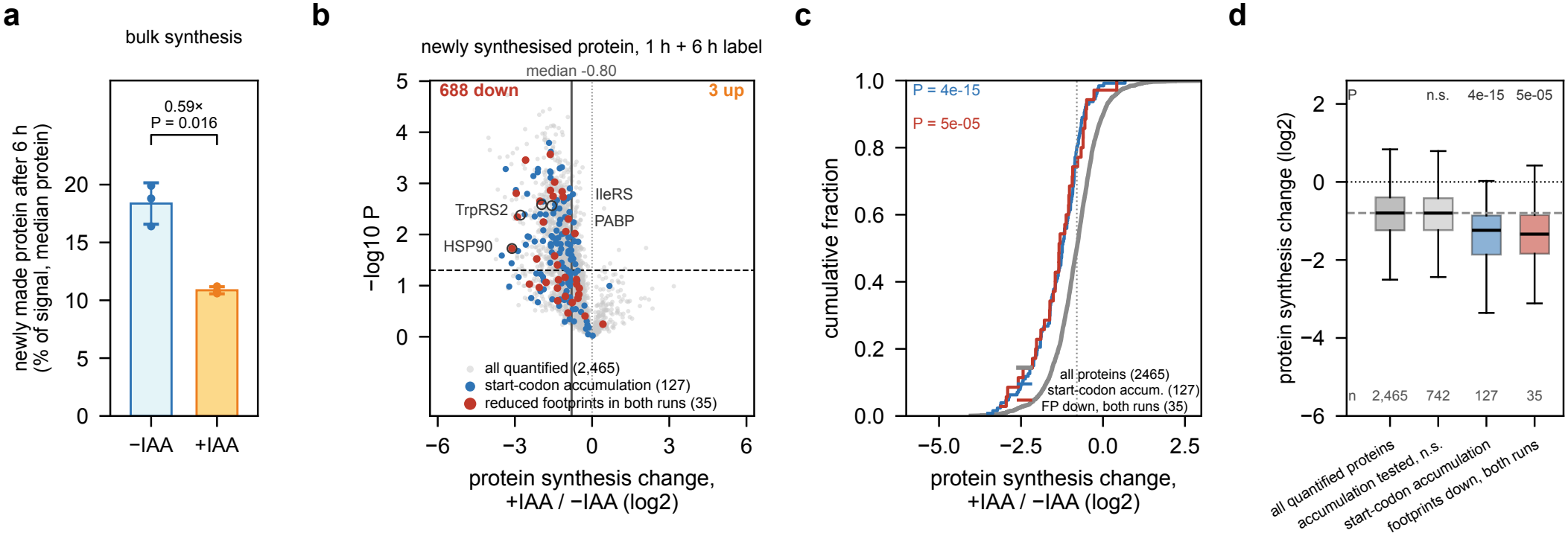
Protein synthesis following DDX60 depletion measured by pulsed SILAC. **a**, Fraction of newly synthesised protein during the 6 h labelling period, expressed as the median across proteins for each sample. Ratio of means and *P* value (Welch’s t-test) are indicated above the bars. **b,** Volcano plot of changes in newly synthesised proteins following DDX60 depletion (n = 2,465 proteins). Blue, proteins encoded by mRNAs with increased start-codon occupancy (n = 127); red, proteins encoded by mRNAs with reduced ribosome footprints in both experiments (n = 35); grey, all others. Vertical line, median of all proteins; dashed line, *P* = 0.05. Circled proteins are discussed in the text. Corner labels indicate proteins with at least twofold changes (*P* ≤ 0.05). **c,** Cumulative distributions of the fold changes in **b**. *P* values indicate comparisons of each class against all other quantified proteins (Mann–Whitney test). **d,** Box plots of the distributions in **c**, including proteins encoded by mRNAs without increased start-codon occupancy as an internal control. Boxes indicate median and interquartile range (IQR); whiskers, 1.5× IQR; outliers are not shown. Upper labels, *P* values (Mann–Whitney test against all other quantified proteins); lower labels, protein numbers. Dashed lines indicate no change and the median of all quantified proteins. **a,** Data are mean ± s.d. (n = 3 biologically independent samples per condition). **b–d,** Fold changes and *P* values are derived from heavy-channel proteomic analysis (see Methods). All statistical tests are two-sided. NS, not significant (*P* > 0.05).

## Discussion

Our study reveals how the conserved eukaryotic translation initiation machinery has acquired additional molecular components that may expand its regulatory capacity in apicomplexan parasites.

Given the unusually long 5′UTRs of apicomplexan mRNAs and the absence of a recognizable DHX29 orthologue, an attractive hypothesis was that DDX60 facilitates ribosomal scanning through structured 5′UTRs. Unexpectedly, our ribosome profiling data point toward a different function. The widespread accumulation of ribosomes at start codons and within early coding sequences, without substantial changes in start-codon selection, suggests that DDX60 facilitates the progression of initiation complexes toward productive elongation. Furthermore, the greater accumulation of ribosomes at start codons on transcripts with shorter 5′UTRs argues against a primary role for DDX60 in scanning through long and structured 5′UTRs, although a contribution to this process cannot be excluded.

A particularly intriguing aspect of our findings is that DDX60 associates with the translation machinery before mRNA recruitment, yet its depletion affects ribosome dynamics at and immediately downstream of the start codon. This raises the possibility that the molecular composition of the 43S pre-initiation complex influences the functional competence of ribosomes at subsequent stages of translation. The direct interaction of DDX60 with the initiator tRNA_i_^Met^ (Fig. 3 h-i) and its positioning within the mRNA path suggest that conformational rearrangements of DDX60 may be coupled to the progression of initiation complexes. However, the precise molecular mechanism by which DDX60 promotes productive translation remains unclear. Whether DDX60 regulates initiator tRNA_i_^Met^ accommodation, conformational transitions within the initiation complex, ribosomal subunit joining or the transition into early elongation remains to be established. Further structural and biochemical studies will be required to distinguish between these possibilities and determine the contribution of its ATPase activity to translation initiation.

Despite the widespread effects of DDX60 depletion on ribosome dynamics, individual mRNAs exhibit markedly different sensitivities to its depletion (Fig. 6i). The preferential reduction in relative translation efficiency of transcripts encoding proteins associated with parasite secretion and virulence raises the possibility that DDX60 contributes to coordinating protein synthesis with the specialized requirements of intracellular parasites (Fig. 6k). However, the lack of correlation between start-codon accumulation and changes in relative translation efficiency suggests that altered ribosome dynamics at initiation sites alone cannot explain this selectivity. Whether these phenotypes reflect distinct molecular functions of DDX60 or differential sensitivities of individual mRNAs to perturbations in the initiation machinery remains unclear. The complementary findings from ribosome profiling and pSILAC (Fig. 7) further indicate that DDX60 supports the production of proteins required for cellular metabolism and protein homeostasis.

The requirement for DDX60 in parasite replication highlights the biological importance of this additional component of the translation initiation machinery. Although the reduced abundance of proteins associated with the inner membrane complex and parasite cytoskeleton may contribute to the replication defect, whether these proteins represent direct translational targets of DDX60 remains to be established. Interestingly, the capacity of parasites to resume proliferation following prolonged DDX60 depletion, together with increased BAG1 abundance under alkaline stress conditions, raises the possibility that DDX60-dependent translation influences the balance between parasite proliferation and adaptation to environmental stress.

Perhaps the most unexpected finding of this study is the identification of Trx1 as a structural component of the translation pre-initiation complex. The interaction of Trx1 with DDX60 through its canonical substrate-recognition surface, together with the proximity of a previously identified site of DDX60 S-nitrosylation^63^ to the catalytic cysteine of Trx1, raises the possibility that cellular redox signals directly regulate translation initiation. Such a mechanism could be particularly relevant during infection, when parasites are exposed to reactive oxygen and nitrogen species generated by the host immune response. In addition to its potential catalytic function, Trx1 may contribute to DDX60 stability (Fig. 4i). However, whether Trx1 directly regulates the redox state of DDX60, contributes to its stability independently of its catalytic activity, or performs both functions remains unknown. The divergence of the Trx1-binding interface between apicomplexan and kinetoplastid DDX60 (Fig. 3l) further suggests that this interaction may represent a lineage-specific adaptation of the translation initiation machinery.

Together, our findings reveal an additional layer of regulation within the conserved eukaryotic translation initiation machinery and raise fundamental questions regarding how the molecular composition of pre-initiation complexes influences subsequent stages of translation and how cellular redox signals may be integrated into the regulation of protein synthesis. Understanding these mechanisms will provide important insights into the contribution of translational regulation to parasite proliferation, differentiation and adaptation to the host environment, while potentially revealing new opportunities for therapeutic intervention.

## Methods

### Ethics Statement

All research described in this manuscript complies with relevant ethical regulations. The studies were reviewed and approved by the Institutional Biosafety Committee at the University of Michigan (protocol numbers IBCA00000926 and IBCA00002382) and at Iowa State University (IBC-26-004).

### Parasite and Host Cell Culture

#### Host cell maintenance

Human foreskin fibroblasts (HFFs; Hs27, #ATCC-CRL-1634) were maintained in D10 medium [DMEM (Fisher Scientific; #10-013 cv), 10% heat-inactivated cosmic calf serum (Cytiva; #SH30087.03), 2 mM L-glutamine (Corning; #25-005-Cl), 50U/mL penicillin-streptomycin (Gibco; #15070063)] at 37°C and 5% CO_2_.

#### Tachyzoite propagation

*T. gondii* tachyzoites were propagated in confluent HFF monolayers under the conditions described above.

#### Bradyzoite Differentiation

To induce bradyzoite formation, infected HFF monolayers were switched to alkaline-stress medium one day post-infection. This medium consisted of RPMI 1640 without NaHCO_3_ (Cytiva; #SH30011.02), supplemented with 50 mM HEPES (Sigma; #H3375), 3% heat-inactivated fetal bovine serum (Corning, #MT35010CV), and 50 U/mL penicillin-streptomycin. The final pH was adjusted to 8.2-8.3 using NaOH. Cultures were then incubated at 37°C under ambient CO_2_, with the medium replaced daily.

### Generation of *T. gondii* strains

Oligonucleotides were synthesized by IDT or Sigma-Aldrich. Guide RNA expression plasmids were constructed by substituting the native guide sequence in the pCas9/sgRNA/Bleo^70^ plasmid with target-specific sequences via Q5® Site-Directed Mutagenesis (New England Biolabs; #E0554S). The sequences for all guide RNAs and repair templates are listed in Supplementary Table 1.

#### Generation of the mAID-3×HA-DDX60 T. gondii strain

The ME49/TIR1/mAID-3×HA-DDX60 (mAID-3×HA-DDX60) strain was generated by endogenous N-terminal tagging of DDX60 in the ME49/TIR1 parental strain^67,71^. This was achieved using a CRISPR/Cas9-mediated knock-in strategy. A guide RNA was designed to target the N-terminus of DDX60 near the start codon and was generated using oligonucleotides P1 and P2. The homology-directed repair template was produced by PCR amplification of the pmAID-3×HA plasmid^72^ using primers P3 and P4. ME49/TIR1 parasites were co-transfected with 100 μg of the gRNA and 100 μg of the repair template. Selection was applied one day post-transfection using 50 μg/ml phleomycin (InvivoGen, # ant-ph-1) for 4-6 hours. Clonal isolates were subsequently obtained by serial dilution and plaque assay over 10 days. Positive clones were initially identified by PCR screening with primers P5 and P6. Correct integration of the mAID-3×HA tag was further verified by PCR amplification and sanger sequencing of the modified locus using the same primer set.

#### Generation of the mAID-3×HA-TRX1 T. gondii strain

The ME49/TIR1/mAID-3×HA-TRX1 (mAID-3×HA-TRX1) strain was generated by endogenous N-terminal tagging of thioredoxin in the ME49/TIR1 parental strain^67,71^ using a CRISPR/Cas9-mediated knock-in strategy. A guide RNA was designed to target the N-terminus of thioredoxin near the start codon and was generated using oligonucleotides P7 and P8. The homology-directed repair template was produced by PCR amplification of the pmAID-3×HA plasmid^72^ using primers P9 and P10. ME49/TIR1 parasites were co-transfected with 100 μg of the gRNA and 100 μg of the repair template. One day post-transfection, parasites were selected with 50 μg/ml phleomycin (InvivoGen, # ant-ph-1) for 4-6 hours before clones were isolated by serial dilution and plaque formation over 10 days. Positive clones were initially identified by PCR screening with primers P11 and P12. Correct integration of the mAID-3×HA tag was further verified by PCR amplification and sanger sequencing of the modified locus using the same primer set.

### Western blotting assays

#### Inducible protein degradation time course

HFFs were seeded in T25 flasks and grown to confluence in D10 medium. On day 0, cells were infected with *T. gondii* tachyzoites expressing either mAID-3×HA-DDX60 or mAID-3×HA-TRX1 (5.7–6.7 × 10⁶ parasites per flask). For the DDX60 depletion time-course, 500 µM indole-3-acetic acid (IAA; Sigma; #I2886) was added on day 1 to induce protein degradation. For the thioredoxin depletion time-course, IAA was added 1– or 2-days post-infection. The vehicle control (ethanol) was applied for 2 hours (DDX60) or 4 hours (thioredoxin) to generate the “control” sample. Parasites were harvested at the following time points post-IAA addition: control, 10, 30, 60, and 120 minutes for DDX60; and control, 1, 2, 3, and 4 hours for thioredoxin. At each time point, host cell monolayers were scraped, parasites released by mechanical disruption through a 25-gauge needle and purified by filtration through a 3 μm Isopore™ membrane filter (Millipore; # TSTP02500). Parasite numbers were determined using a hemocytometer.

#### Alkaline Stress-Induced Differentiation Assay

Confluent HFF monolayers in D150 plates were infected with 5 × 10^5^ parasites of the indicated genotype (WT, mAID-3×HA-DDX60, or mAID-3×HA-TRX1) and differentiation was induced by alkaline stress as described in “Bradyzoite Differentiation”. For conditional knockdown, cultures received either ethanol (vehicle control) or 500 µM IAA daily, together with the daily medium change. After 7 days of alkaline stress, parasites were harvested by cell scraping, sequential passage through 20– and 25-gauge needles, pepsin digestion, and filtration through a 3 μm Isopore™ membrane filter (Millipore; # TSTP02500).

#### Parasite Lysis and Western Blotting

For both the protein degradation and differentiation assays, harvested parasites were lysed on ice for 10 min in RIPA buffer (Thermo Scientific, #89900) supplemented with protease inhibitor cocktail (Roche, #11836153001). Lysates were clarified by centrifugation at 21,130 × g for 10 min at 4 °C. Supernatants were mixed with 5X SDS-PAGE sample buffer containing β-mercaptoethanol, giving final concentrations of 1X sample buffer and 2% β-mercaptoethanol. Samples were boiled for 5-10 minutes at >90 °C, and stored at −20 °C until analysis.

Protein lysates were separated by SDS-PAGE and transferred to 0.45 μm nitrocellulose membranes (Bio-Rad) by wet transfer. DDX60 time-course samples were resolved on 4–20% Mini-PROTEAN TGX gradient gels (Bio-Rad, #4561096) and transferred at 16 V for 10 h at 4°C in high Tris-glycine transfer buffer (50 mM Tris, 380 mM glycine, 0.1% SDS, and 20% methanol). TRX1 time-course samples were resolved on 15% polyacrylamide gels and transferred at 100 V for 80 min at 4°C in standard transfer buffer (25 mM Tris, 190 mM glycine, 0.1% SDS, and 20% methanol). Differentiation assay samples were resolved on 10% polyacrylamide gels and transferred at 100 V for 80 min at 4°C using the same standard transfer buffer.

#### Immunoblotting, Detection, and Quantification

Membranes were blocked for 30 min at room temperature in 5% non-fat dry milk in PBS containing 0.05% Triton X-114 and 0.05% Tween-20. Primary antibodies were diluted in 1% milk in the same buffer and incubated with membranes for 1 h at room temperature or overnight at 4°C. The primary antibodies were rat anti-HA (clone 3F10; 1:2,500; Roche, #11867423001), rabbit anti-BAG1 (1:5,000; Carruthers laboratory), mouse anti-TgActin (1:2,000; from Dominique Soldati-Favre), and rabbit anti-TgActin (1:20,000; from L. David Sibley). Membranes were washed three times in PBS containing 0.05% Tween-20 and incubated for 1 h at room temperature with HRP-conjugated secondary antibodies (1:5,000) diluted in the same buffer used for primary antibodies.

Signals were detected using SuperSignal West Pico PLUS or SuperSignal Femto Maximum Sensitivity chemiluminescent substrates (Thermo Fisher, #1863096 and #34095). Blots were imaged on a Syngene PXi6 imaging system with Genesys software (v1.8.2.0), and band intensities were quantified using Fiji (v2.9.0/1.53t).

### Plaque Assay

HFFs were grown to confluence in 6-well plates with D10 medium. For each experiment, 500 parasites of the wild-type (ME49/TIR1 parental strain^67,71^), mAID-3×HA-DDX60, or mAID-3×HA-TRX1 strains were added to each well. After 4 h of invasion, unbound parasites were removed by washing the monolayers three times with PBS. Fresh D10 medium containing either vehicle (100% ethanol) or 500 µM IAA was added. Cultures were maintained for 10 days at 37°C in 5% CO2 and then fixed with 4% formaldehyde for 10 min, washed once with PBS, and stained with crystal violet (2% crystal violet, 20% ethanol) for 20 min at room temperature. Monolayers were washed with PBS and air-dried before imaging.

Plaques were imaged using a Molecular Imager® Gel Doc™ XR System (Bio-Rad) and Image Lab™ software (v6.0.1). Plaque number and size were quantified with Fiji. Thresholding was applied to identify plaques, followed by the “Analyze Particles” function to determine plaque size and count. For each biological replicate, plaque measurements were averaged from two technical replicates.

Plaques were quantified from three independent experiments, with the following total numbers analyzed per condition: WT + ethanol, n = 348; WT + IAA, n = 337; mAID-3×HA-DDX60 + ethanol, n = 269; mAID-3×HA-DDX60 + IAA, n = 0; mAID-3×HA-thioredoxin + ethanol, n = 384; mAID-3×HA-thioredoxin + IAA, n = 398.

### Replication Assay

HFFs were grown to confluence on glass coverslips in 6-well plates. For each experiment, 6 ×10^6^ parasites of the wild-type (WT) or mAID-3×HA-DDX60 strains were added to each well. After 2 h of invasion, unbound parasites were removed by washing the monolayers three times with PBS, and fresh D10 medium containing either vehicle (100% ethanol) or 500 µM IAA was added. Cultures were maintained for 24 h at 37°C in 5% CO_2_.

Cells were fixed with 4% formaldehyde for 10 min, permeabilized in 0.1% Triton X-100 in PBS for 10 min, and blocked for 30 min in 10% FBS in PBS. Parasites were labelled overnight at 4°C with rabbit anti-GAP45 antibody^73^ (1:1000; Soldati lab, University of Geneva), followed by a 1 h incubation at room temperature with goat anti-rabbit Alexa Fluor 488 secondary antibody (1:1000; Invitrogen #A11008). Samples were washed three times after each step and mounted in Mowiol (Calbiochem; #475904).

Images were captured on a Zeiss Axio Observer Z1 microscope using a 63×/1.40 NA oil objective, using identical settings for all samples. GAP45 staining outlined individual parasites, and phase-contrast images confirmed vacuole boundaries. For each condition, parasites per vacuole were counted in 30 fields per independent experiment (n = 3), which contained 44-182 vacuoles in total, and the percentage of vacuoles containing 1, 2, 4, 8 or 16 parasites was calculated for each experiment. Data are presented as mean ± s.d.

### Ribosome Profiling and RNA Sequencing

Ribosome profiling was performed in two independent experiments following 1 or 2 h of auxin-induced DDX60 depletion, using distinct library preparation protocols and a common downstream computational pipeline.

#### Parasite culture, DDX60 depletion and footprint isolation (2 h experiment)

For each biological replicate, twelve D150 dishes of confluent HFFs were infected with mAID-3×HA-DDX60 parasites at up to 4 × 10^7^ parasites per dish and maintained at 37 °C in 5% CO2 in D10 medium. Two days post-infection, six dishes were treated with 500 µM IAA to induce DDX60 depletion, and six dishes received an equivalent volume of ethanol as a vehicle control. Treatments lasted 2 h before harvest. Three independent biological replicates were generated, each with matched vehicle– and IAA-treated samples.

Monolayers were rinsed with ice-cold intracellular buffer (25 mM HEPES-KOH pH 7.5, 142 mM KCl, 5 mM MgCl2, 5 mM NaCl) containing 100 µg/mL cycloheximide. Intracellular parasites were released from host cells by scraping into ice-cold intracellular buffer, passed through a 25-gauge needle, and filtered through a 3 μm Isopore™ membrane filter (Millipore; # TSTP04700). Parasites were pelleted at 1,200 × g for 10 min at 4 °C and washed three times with intracellular buffer. Pellets were flash-frozen in liquid nitrogen and stored at −80 °C until all biological replicates had been collected.

Parasite pellets were lysed in 500 μL of ice-cold lysis buffer (20 mM HEPES, pH7.5, 100 mM KCl, 5 mM MgCl2, 1% Triton X-100, 100 μg/mL cycloheximide, 500 U/mL RNasein Plus (Promega; #A N2611), and protease and phosphatase inhibitor (Thermo Fisher; #A32961) by pipetting and ten passages through a 28-gauge needle (BD, #329424). Lysates were clarified by centrifugation at 20,000 × g for 10 min at 4°C, and the supernatants were transferred to new tubes. For each lysate, 430 µL was stored at −80 °C for ribosome isolation.

Ribosome profiling protocol was based on the methods of Wagner et al^74^. Lysates were digested with RNase I (Thermo Fisher; #AM2294) at 100U per 3 A260 units of whole cell extract for 5 min on ice, and the reaction was stopped with SUPERase·In™ RNase Inhibitor (Invitrogen, #AM2696). Digested lysates were loaded on 10-50% (w/v) sucrose gradients (20 mM HEPES, pH 7.4, 100 mM KCl, 5 mM MgCl2, 2 mM DTT, 100 µg/mL cycloheximide, 20 U/mL SUPERaseIn) and centrifuged in a Beckman SW41 rotor at 40,000 rpm for 3-3.5 h at 4 °C. Gradients were fractionated on a Biocomp Piston Gradient Fractionator with continuous A260 monitoring (FlowCell software, v2.00 T), and the fractions corresponding to the 80S peak were collected. RNA was extracted from each fraction with an equal volume of acid phenol-chloroform (20,000 × g, 20 min, 4 °C) followed by two chloroform extractions and precipitated with isopropanol and GlycoBlue at −80 °C overnight.

#### Library preparation and sequencing

For the 1 h depletion experiment, ribosome-protected fragments (RPFs) were isolated using TRIzol and the Direct-zol RNA Miniprep kit (Zymo Research, R2052). RPFs were denatured using a 1:1 mixture with 2× sample loading buffer (98% v/v formamide, 10 mM EDTA, 300µg/mL bromophenol blue) at 95 °C for 3 minutes, and further purified using size selection from a 15% TBE-Urea gel (200V for 65 minutes). The 26 – 32 nucleotide band was cut from the gel, RNA extracted by freezing gel slices in 400 µL RNA gel extraction buffer (300 mM NaOAc, 1 mM EDTA, 0.25% v/v SDS), and rotating at room temperature for 5-6 hours. RNA was precipitated with 500 µL isopropanol and 2.0 µL GlycoBlue at –20 °C overnight; pellets were washed once in chilled 70% ethanol, and subjected to end-repair with T4 PNK (Lucigen, 37 °C for 1 hr).

End-repaired RNA was cleaned up with the RNA Clean and Concentrator kit (Zymo), ligated to a 3′ linker (6.67% w/v PEG-8000, 6.67 mM dithiothreitol, 1× T4 RNL2 Truncation buffer, 6.67 U/uL T4 RNA ligase 2 Deletion mutant, 0.33 U/uL T4 RNA ligase I) for 3 hours at room temperature. Linker reactions were removed with 5′ deadenylase (New England Biolabs) and Rec J Exonuclease (NEB), and cDNA was generated with EpiScript RT enzyme (Lucigen, 50 °C for 30 minutes) followed by reaction clean up with exonuclease I (Lucigen, 37 °C for 30 minutes), RNase I/Hybridase (Lucigen, 55 °C for 5 minutes) and the Oligo Clean and Concentrator Kit (Zymo).

cDNA was mixed 1:1 with 2× sample loading buffer, boiled, and purified with a 10% TBE-Urea gel (70 minutes, 175V). The product between 70 – 90 nucleotides was excised from the gel, and DNA was extracted with 450 µL DNA extraction buffer (300 mM NaCl, 10 mM Tris, 1 mM EDTA, 0.02% SDS) with a flash-freeze on dry ice (30 minutes) and rotation at 22 °C for 6 hours. DNA was precipitated with 700 µL isopropanol and 2 µL GlycoBlue at –80 °C overnight followed by centrifugation at 14,500 rpm for 45 minutes at 4 °C. DNA pellets were washed once in 80% ethanol and pellets were air-dried and dissolved in 11 µL of water, which was then circularized with the addition of 9 µL of CircLigase I mix (1M betaine, 1× CircLigase Buffer (Lucigen), 2.5 mM MnCl2, 50 µM ATP, 5U/uL CircLigase I (Lucigen) at 60 °C for 3 hours with heat inactivation at 80 °C for 10 minutes.

Circularized cDNA was quantified using quantitative real-time PCR (10 µL of 2× SYBR-Green mastermix (Thermo), 2 µL of cDNA, 6 µL water, 1 µL forward and reverse primer each) for twenty cycles, using the following PCR primers (JRP_qPCR-ribo-F2 primer: CAGAGTTCTACAGTCCGACGAT; JRP_qPCR-ribo-R2 primer: AGACGTGTGCTCTTCCGATCT). Library PCR amplification was performed with 10 µL of 2× Phusion HiFi master mix (New England Biolabs), 8 µL of cDNA sample, 1 µL of the forward library primer (AATGATACGGCGACCACCGAGATCTACACGTTCAGAGTTCTACAGTCCGACG) and 1 µL of the appropriate barcoded reverse primer. PCR reactions were run with the following cycle conditions: 98 °C for 1 minute, followed by 12-15 cycles of 94 °C for 16 seconds, 55 °C for 6 seconds, and 65 °C for 11 seconds, with a final extension of 65 °C for 1 minute.

PCR products were mixed with 6× gel loading buffer and size-selected on an 8% TBE gel, 100V for 75 minutes. The product at ∼150 bps was gel-excised, placed in 400 µL of DNA extraction buffer, flash frozen on dry ice for 30 minutes, thawed at 22 °C for 6 hours on a rotating platform, and DNA was precipitated with 700 µL of isopropanol with 2 µL of GlycoBlue overnight at –80 °C. Samples were then centrifuged at 14,500 rpm for 45 minutes; DNA pellets were washed once in 80% ethanol, air-dried, and dissolved in 18 µL of 5 mM Tris. Samples were quantified by DNA Qubit (Thermofisher) and library size was confirmed using an Agilent TapeStation (Agilent). Libraries were sequenced at the University of Michigan Advanced Genomics Core with a NovaSeq X instrument.

For the 2 h experiment, footprint size selection and library preparation were performed as described in Wagner, Bohlen et al.,^74^, following the DSP procedure of that protocol. The resulting libraries carry the template-switching oligo and poly(A) tail of the small-RNA-seq chemistry used there, which determines the trimming described below, and were sequenced single-end on an Element AVITI instrument over two lanes per library; the lanes were merged before processing.

#### Read processing and alignment

Both experiments were processed using the same computational pipeline (pipeline/ in the analysis repository), with the 1 h experiment reprocessed from the original FASTQ files for direct comparison (Fig. 6j–l).

Only the trimming step differs between the experiments, because the two library chemistries differ. Reads of the 2 h experiment were trimmed with cutadapt, removing the three 5′ nucleotides contributed by the template-switching oligo and then the poly(A) tail and adapter (-u 3 –q 20 –a ‘A{15}’ –e 0.2 –O 6 –m 15). Reads of the 1 h experiment were trimmed of the TruSeq small-RNA adapter instead (–a AGATCGGAAGAGCACACGTCTGAACTCCAGTCAC –-trim-n –m 15).

Trimmed reads were depleted of *T. gondii* rRNA by alignment to an rRNA reference with bowtie2 (--very-sensitive, unaligned reads retained), filtered to a maximum length of 50 nt, and depleted of human (host) rRNA by a second bowtie2 alignment with the same settings. The remaining reads were aligned to the *T. gondii* ME49 transcriptome (ToxoDB release 68) with BBMap (minid=0.90 maxindel=3 ambiguous=all k=13 local=t) and the alignments were sorted and indexed with samtools. Read counts at every step are reported in Extended Data Fig. 12a, k.

Processing was performed on a SLURM cluster and a second Linux server using identical software versions and pinned conda environments.

#### Footprint selection, P-site assignment and artefact filter

Primary alignments on the sense strand with a length of 25–31 nt were retained as ribosome footprints and assigned to P-sites with a constant offset of 12 nt from the 5′ end. The offset was determined from length-resolved start-codon metagenes: the 5′-end peak lay 12 nt upstream of the A of the AUG for every footprint length between 22 and 31 nt, and this offset places the dominant fraction of CDS P-sites in frame 0 (Extended Data Fig. 12c, m). Start codons are defined as P-sites at positions −1 to +1 relative to the A of the AUG, and the CDS body as CDS start + 30 nt to CDS end − 30 nt. To exclude transcripts whose coverage is dominated by single positions, each CDS of at least 150 nt was divided into 50 equal bins and a transcript was flagged if the two fullest bins held more than 80 % of its CDS P-sites in any library with at least 20 CDS P-sites. The 17 flagged transcripts were removed from every analysis. Per-transcript P-site counts were computed for the CDS, CDS body, start codon and UTRs of protein-coding genes in ToxoDB release 68.

#### Metagenes and region densities

Start– and stop-codon metagenes were computed as P-sites per position per 1,000 P-sites in the CDS body of the same library, averaged over transcripts and then over the libraries of a condition (mean ± SD over batch-matched pairs). For the length-scaled 5′UTR–CDS–3′UTR profile and for the region densities, transcripts with a CDS of at least 600 nt, both UTRs of at least 50 nt and at least 30 CDS P-sites in every library were used (n = 1,568). Each transcript was divided into 25 (5′UTR), 100 (CDS) and 25 (3′UTR) length-scaled bins, and the density of each bin was divided by the CDS-body density of the same transcript before averaging, so that every transcript contributes equally regardless of expression.

For the 1 h experiment, the start-codon metagene was extended 300 nt into the CDS (Extended Data Fig. 12n). Only CDSs of at least 372 nt were used, and the normalisation was computed on the same subset, so that the profile is not pulled down by transcripts whose CDS ends inside the window; the profile was summed per codon and smoothed over three codons.

For region densities (Fig. 6d), a P-site was assigned to the 5′UTR at positions up to 4 nt upstream of the A of the AUG, to the start codon at −1 to +1, to codons 2–10 at +3 to +29, to the stop codon at −3 to +2 relative to the first nucleotide of the stop codon, and to the 3′UTR downstream of it. Each region was expressed per nucleotide and divided by the CDS-body density of the same transcript before averaging over transcripts.

For the coverage tracks of Fig. 6l, P-sites were counted per nucleotide of the transcript, expressed per million transcript-assigned P-sites of the same library, averaged over the libraries of a condition and smoothed with a 45-nt running mean; the tracks end 150 nt after the stop codon.

#### uORF prediction and translated uORFs

AUG-initiated open reading frames located entirely within annotated 5′UTRs were predicted from the transcript sequences. A uORF was called translated if, pooled across the six libraries of the 2 h experiment and blind to condition, it was at least 6 codons long and carried at least 10 P-sites between the uAUG and its last sense codon, with at least three distinct codons covered and at least 50 % of P-sites in frame 0. This gave 3,930 translated uORFs in 1,629 mRNAs.

#### Per-transcript start-codon occupancy

Changes in start-codon occupancy relative to the CDS body were estimated per transcript with DESeq2 using the interaction model ∼ batch + condition + region + condition:region, where region denotes the start-codon and CDS-body counts of the same library. Size factors were estimated on CDS-body counts (median of ratios) and shared by both regions of a library, so that a global shift in start-codon occupancy is retained rather than normalised away. Transcripts with at least 3 start-codon P-sites summed over libraries and a mean of at least 10 CDS-body P-sites were tested (n = 1,552 main ORFs; n = 1,358 mRNAs for the uORF test, where the uAUGs of an mRNA were summed). The shift of the distribution of per-transcript log2 fold changes was tested with a two-sided Wilcoxon signed-rank test.

#### Differential footprint abundance and translational efficiency

Differential abundance of CDS footprints was tested separately for each experiment with DESeq2 using ∼ batch + treatment on CDS counts, so that the two experiments remain statistically independent and no RNA-seq is required. Transcripts changed at padj < 0.05 in the same direction in both experiments define the shared target set (53 down, 8 up of 3,251 transcripts tested in both; Fig. 6j), and the agreement between the experiments is reported as the Spearman correlation of the fold changes of all transcripts tested in both.

Translational efficiency was quantified with xtail (bins = 1000, minMeanCount = 10) on the matched footprint and RNA-seq counts of the 1 h experiment, on a CDS basis (3,458 transcripts tested; Fig. 6i). The 2 h experiment has no matched RNA-seq; translational efficiency is therefore not reported for it, and the comparison between experiments is made on footprint changes instead. For the RNA-seq libraries of the 1 h experiment the original alignments are no longer available; the count matrices were reconstructed exactly from the deposited RPM table (raw_i = round (RPM_i / min non-zero RPM); validated by integer residuals of ∼1e-9 and by the recovery of odd counts) and are used for translational efficiency and for the sequencing-depth panel of Extended Data Fig. 12k, where they are reported as reads assigned to coding sequences rather than as aligned reads.

#### Origin of the ribosomes that accumulate at initiation sites

The increase in P-sites in the 5′UTR and in codons 2–10 was decomposed by position class (upstream or downstream AUGs, in or out of frame, translated uORFs, and the remaining positions). For each class the share of the +IAA increase that it carries was divided by the share expected if the increase were distributed over the region at random, and the log2 of this ratio was tested against zero with a one-sample t-test over the three batch-matched pairs. Footprint length distributions at start codons and in the CDS body were compared on the same libraries (Extended Data Fig. 12j; analysis/X_start_TE_features.py).

#### mRNA features and gene-ontology analyses

Per-transcript increases in start-codon occupancy were correlated with mRNA features (5′UTR length and GC content, upstream AUGs, predicted and translated uORFs, predicted RNA secondary structure around the start codon and in the early CDS, Kozak context, amino-acid composition of the first 30 residues, CDS length and expression) using partial Spearman correlations, computed as the correlation of the rank residuals after regressing out expression and the start-codon occupancy already present in the control libraries, with Benjamini–Hochberg adjustment (Extended Data Fig. 12f; analysis/X_start_TE_features.py, analysis/Y_start_TE_GO.py).

Gene-ontology annotations were taken from UniProt for *T. gondii* ME49 and propagated to all ancestor terms using the is_a and part_of relations of the basic Gene Ontology (go-basic.obo). Enrichment of a gene set was tested with the hypergeometric distribution against the genes annotated in the same background set (the transcripts tested in both experiments for the shared target set, Fig. 6k; the proteins quantified by mass spectrometry for the proteomic set, Extended Data Fig. 13b), with Benjamini–Hochberg adjustment. Terms were restricted to 5–800 annotated genes and at least 3 hits, and nested terms that pick out an identical set of hit genes were collapsed to the most specific term. For the per-transcript start-codon increase, a rank-based test over all terms was used instead (two-sided Mann–Whitney per term; Extended Data Fig. 12g).

#### Statistics and reproducibility

All tests are two-sided. Library-level ratios were compared between batch-matched pairs with paired t-tests (n = 3 or n = 4 pairs as stated). Per-transcript and per-protein distributions were compared with Wilcoxon signed-rank or Mann–Whitney tests as stated, and multiple testing was controlled with the Benjamini–Hochberg procedure. Correlations are Spearman unless stated otherwise. No statistical method was used to predetermine sample size, and no data were excluded other than the 17 artefact transcripts defined above. Replicate numbers given in the figure legends are biological replicates (independent infections harvested on different days).

#### Software

Read processing and alignment: cutadapt 5.2, bowtie2 2.5.4, BBMap 39.01, samtools 1.21, and Python 3.13.18 with pysam 0.24.1 for P-site assignment (conda environments riboseq and lowinput_ribo on the SLURM cluster, tg_riboseq on the second server; the versions of all of these tools are identical on both machines, and the exported environments are in env/ of the analysis repository). Analysis: Python 3.12.2 with pandas 2.3.3, numpy 2.2.6, scipy 1.15.2, statsmodels 0.14.6, matplotlib 3.10.6, pysam 0.23.3 and openpyxl 3.1.5; R 4.6.0 with DESeq2 1.52.0 and xtail 1.2.0. Gene Ontology: go-basic.obo, release 2026-07-26, with UniProt annotations for *T. gondii* ME49 retrieved on 1 December 2026.

### RNA sequencing

#### Parasite culture and auxin-induced DDX60 depletion

For each biological replicate, twelve D150 dishes containing confluent HFFs were infected with mAID-3HA-DDX60 parasites at a density of 1.5-2.0 × 10^7^ parasites per dish. Cultures were maintained at 37 °C in 5% CO2 in D10 medium. Two days post-infection, six dishes were treated with 500 μM IAA to induce DDX60 depletion, while six dishes received an equivalent volume of ethanol as a vehicle control. Treatments were carried out for 1 h prior to harvest. Four independent biological replicates were generated, each containing matched vehicle– and IAA-treated samples.

#### Lysate preparation and RNA isolation

Intracellular parasites were released from host cells by scraping infected monolayers into ice-cold intracellular buffer (25 mM HEPES-KOH pH 7.5, 142 mM KCl, 5 mM MgCl2, 5 mM NaCl), followed by passage through a 25-gauge needle and filtration through a 3 μm Isopore™ membrane filter (Millipore; # TSTP04700). Parasites were pelleted by centrifugation at 1,200 × g for 10 min at 4 °C and washed three times with intracellular buffer. Cell pellets were flash-frozen in liquid nitrogen and stored at –80°C until all biological replicates had been collected.

Frozen parasite pellets were lysed by resuspension in 400 μL of ice-cold lysis buffer containing 20 mM Tris-HCl (pH8.0), 150 mM NaCl, 5 mM MgCl2, 1mM DTT, 0.05% NP-40, 2 μg/mL cycloheximide, and 25 U/mL TURBO DNase™ (Invitrogen; #AM2238), followed by trituration with a 28-gauge needle (BD, #329424). Lysates were clarified by centrifugation at 20,000 × g for 10 minutes at 4°C, and the supernatants were transferred to fresh tubes.

For each lysate, 100 μL was reserved for total RNA extraction using the Direct-zol RNA Miniprep Kit (Zymo, #R2052). RNA was eluted in 45 μL of nuclease-free water, and 500 ng of total RNA was submitted to the University of Michigan Advanced Genomics Core for RNA sequencing. Poly(A)-selected libraries were prepared and sequenced on an Illumina NovaSeq X Plus platform using a shared 10B 300-cycle flow cell.

### Plasmodium falciparum culture

*Plasmodium falciparum* NF54attB parasites were cultured as previously described^81^ in human O⁺ erythrocytes at 2–5% haematocrit in RPMI 1640 medium (Gibco, #11875093) supplemented with 5 g l⁻¹ AlbuMAX II (Gibco, #11020021), 0.12 mM hypoxanthine (Sigma-Aldrich, #H9377), 25 mM HEPES (Corning, #25-060-CI) and 10 μg ml⁻¹ gentamicin (Gibco, #15750060). Cultures were maintained under static conditions in a candle jar atmosphere (5% O₂, 5% CO₂ and 90% N₂). Parasites were synchronized by treatment with 5% (w/v) D-sorbitol (Sigma-Aldrich, #S6021), and late-stage asexual parasites were enriched by magnetic-activated cell sorting (MACS) using LD separation columns (Miltenyi Biotec, #130-042-901).

### RAPPL purification of *P. falciparum* ribosomes and translation-associated factors

Ribosomes and associated proteins were isolated from *P. falciparum* using RNA affinity purification with poly-lysine (RAPPL), as previously described^53^, with modifications. Briefly, late-stage asexual parasites enriched using LD magnetic separation columns (Miltenyi Biotec) were washed once with 1× PBS and resuspended in 400 μl of modified RAPPL lysis buffer containing 25 mM K-HEPES (pH 7.5), 400 mM potassium acetate, 15 mM magnesium acetate, 1% (v/v) IGEPAL CA-360, 1 mM DTT, protease inhibitor cocktail, 40 U ml⁻¹ RNaseOUT and 4 U ml⁻¹ DNase I. Following incubation on ice for 10 min, lysates were clarified by centrifugation at 21,000g for 10 min at 4 °C. The clarified lysate was diluted eightfold in RAPPL binding buffer containing 100 mM HEPES-KOH (pH 7.5), 10 mM magnesium acetate, 1 mM DTT, protease inhibitor cocktail, 40 U ml⁻¹ RNaseOUT and 4 U ml⁻¹ DNase I. The diluted lysate was mixed with 100 μl of poly-lysine magnetic beads (Molecular Cloning Laboratories) and incubated for 30 min at 4 °C with rotation. Beads were subsequently washed three times with 250 μl of RAPPL wash buffer containing 100 mM HEPES-KOH (pH 7.5), 50 mM KCl, 10 mM magnesium acetate, 1 mM DTT, protease inhibitor cocktail and 40 U ml⁻¹ RNaseOUT. The washed beads were snap-frozen on dry ice and shipped to Columbia University for liquid chromatography–tandem mass spectrometry (LC–MS/MS) analysis.

### Affinity purification of HA-eIF1.2 complexes and cryo-EM grid preparation

#### Parasite culture and harvest

HFF monolayers in D150 dishes were infected with HA-eIF1.2 parasites at 4 × 10^7^ parasites per dish and maintained under normal conditions in D10 medium for 2–3 days. Parasites from approximately 100 dishes were collected over several days. Monolayers were rinsed with ice-cold intracellular buffer (25 mM HEPES-KOH, pH 7.5, 142 mM KCl, 5 mM MgCl_2_, 5 mM NaCl), and intracellular parasites were released by scraping, passage through a 25-gauge needle, and filtration through a 3 µm Isopore™ membrane filter. Parasites were pelleted at 1,000 × *g* for 8 min at 4 °C, washed three times with intracellular buffer, and stored at –80 °C.

#### Lysis and immunoprecipitation

Pellets were resuspended in lysis buffer (50 mM HEPES, pH 7.5, 100 mM KOAc, 4 mM Mg(OAc)_2_, 2% glycerol, 20 U/mL SUPERase•In [Thermo Fisher, #AM2694], 8 U/mL TURBO DNase [Thermo Fisher, #AM2238], and 1× protease inhibitor cocktail [Sigma-Aldrich, #P8340]) and lysed by four freeze–thaw cycles, with lysis confirmed by phase-contrast microscopy. Lysates were cleared by centrifugation at 10,000 × *g* for 30 min at 4 °C and incubated with Pierce™ Anti-HA Magnetic Beads (Thermo Fisher, #88836) (pre-washed three times in wash buffer: 50 mM HEPES, pH 7.5, 100 mM KOAc, 4 mM Mg(OAc)_2_, 2% glycerol) for 2.5 h at 4 °C with rotation. Beads were washed five times with wash buffer, and bound complexes were eluted with 2 mg/mL HA peptide (Thermo Scientific, #26184).

#### Buffer exchange and quantification

Eluates were concentrated and exchanged three times into 20 mM HEPES, 70 mM KOAc, 4 mM Mg(OAc)_2_, 1 mM DTT, 0.1 mM spermidine, and 2% glycerol using 100 kDa molecular weight cut-off centrifugal filters (Amicon; 10,000 × *g*, 4 °C) and recovered by inverting the filter (5,000 × *g*, 2 min). Aliquots of the unmodified sample were analyzed by mass spectrometry. For cryo-EM, sample was cross-linked with 1.5 mM BS3 for ∼45 min.

### Cryo-EM grid preparation, data acquisition and processing

3 µl of 43S/48S ribosomes at 85nM were applied onto glow-discharged UltraAUFoil Gold R1.2/1.3 grids (Quantifoil) pre-coated with a thin layer of graphene oxide (Sigma-Aldrich) made in-house. Cryo-EM grids were prepared using a Vitrobot (ThermoScientific) at 4°C and 100% humidity with a blot time of 8s and blot force of –15 and then plunged into liquid ethane at approximately 93 K.

The dataset was collected on a Titan Krios G4i (ThermoFisher) equipped with a Gatan K3 direct detector and a BioQuantum imaging filter at a magnification of 105,000X, resulting in a pixel size of 0.832 Å/pixel. For each exposure, 60 frames were collected with a dose of 1 e/Å^2 per frame. The target defocus range was set between –1.2 µm and –3.0 µm.

#### Image processing

Micrographs were processed using Relion-5.0. Motion correction was carried out using Relion’s built-in implementation. Contrast Transfer Function (CTF) estimation was performed using CTFFIND4.1. The selected 2D classes were utilized for reference-based 3D classification. A cryo-EM map of a human 48S ribosome was used as a reference after low-pass filtering to 60 Å. Classes of particles exhibiting DDX60 or eIF3 density were selected for Bayesian polishing in RELION to correct beam-induced motion. Following polishing and CTF refinement, mask classification was conducted focusing on the DDX60 or eIF3.

#### Model building and refinement

We initiated model building and refinement by rigid-body fitting the prior structure of the Toxo ribosome and alpha fold predicted DDX60 or eIF3 into the cryo-EM map using Coot.

Subsequently, we refined the model using Phenix for real-space refinement, followed by manual fitting to address any outliers.

## Mass spectrometry

### 1. SILAC-TMT experiment

#### Sample preparation

For SILAC-TMT proteomic analysis, three independent biological replicates of the mAID-3HA-DDX60 parasite strain were generated. For each biological replicate, approximately 3 × 10⁷ parasites was used to infect eight D150 dishes containing confluent HFF monolayers. SILAC labeling medium was prepared using DMEM formulated for SILAC supplemented with 10% dialyzed fetal bovine serum (Gibco, # A3382001), 10 mM HEPES (Corning, # MT25060CI), 2 mM L-glutamine (Corning; #25-005-CI), 50 U/mL penicillin-streptomycin (Gibco; #15070063), and isotopically labeled amino acids consisting of 0.1264 mg/mL 13C6,15N4 L-arginine-HCl (Thermo Scientific, PI89990) and 0.087 mg/mL 13C6,15N2 L-lysine-2HCl (Thermo Scientific, PI88209).

To induce DDX60 depletion, infected monolayers were treated for 1 h with either vehicle control (100% ethanol) or 500 µM IAA. Following the initial 1 h treatment period, the culture medium was replaced with SILAC labeling medium containing the corresponding treatment (vehicle or IAA), and parasites were metabolically labeled for an additional 6 h.

Following SILAC labeling, infected monolayers were washed with ice-cold intracellular buffer (25 mM HEPES-KOH, pH 7.5, 142 mM KCl, 5 mM MgCl₂, and 5 mM NaCl), and intracellular parasites were released by scraping, passage through a 25-gauge needle, and filtration through a 3 μm Isopore™ membrane filter (Millipore; # TSTP04700). Parasites were pelleted by centrifugation at 1,000 × g for 8 min at 4 °C and washed three times with 14 mL of intracellular buffer. Parasite pellets were lysed in RIPA buffer (Thermo Scientific, #89900) supplemented with EDTA-free protease and phosphatase inhibitors (Thermo Scientific, #A32961) for 10 min on ice. Lysates were clarified by centrifugation at maximum speed for 10 min at 4 °C, and protein concentrations were determined using the Pierce BCA Protein Assay (Thermo Scientific, #A65453).

For each sample, protein lysates were normalized to 88 μg total protein in a final volume of 32 μL using RIPA lysis buffer. Normalized samples were flash-frozen in liquid nitrogen and submitted to the University of Michigan Proteomics Resource Facility for quantitative SILAC-TMT mass spectrometry analysis.

#### Protein Digestion and TMT labeling

Cysteines were reduced with 5 mM DTT (30 min, 45°C) and alkylated with 15 mM 2-chloroacetamide (30 min, room temperature) in the dark. Proteins were digested overnight (∼16 h) at 37°C with constant agitation using 2.4 µg Trypsin/Lys-C Mix (Promega), and the reaction was quenched by acidification. Peptides were desalted using Sep-Pak C18 cartridges (Waters) and dried by SpeedVac before resuspension in 100 µL of 100 mM triethylammonium bicarbonate (TEAB).

TMT 6-plex reagents (Thermo Fisher Scientific, Cat# ZL397938) were dissolved in 41 µL anhydrous acetonitrile, and labeling was performed by incubating peptides with the TMT reagent for 1 h at room temperature. Control replicates 1–3 were labeled with TMT channels 126–128, and IAA-treated replicates 1–3 were labeled with channels 129–131. The labeling reaction was quenched with 8 µL of 5% hydroxylamine for 15 min.

For TMT-based quantification, 90 µL (53.2 µg) from each labeled sample was pooled (300 µg total) and fractionated into 12 fractions by high-pH reversed-phase HPLC using a 300 Extend C18 column (3.5 µm, 2.1 × 150 mm; Agilent) on an Agilent 1260 system. For SILAC-based quantification, the remaining 34.8 µg from each sample was kept separate and fractionated into three fractions using a Pierce High-pH Reversed-Phase Peptide Fractionation Kit (Thermo Scientific, Cat# 84868). All fractions were dried and reconstituted in 9 µL of 0.1% formic acid/2% acetonitrile prior to LC-MS/MS analysis.

#### Liquid chromatography-mass spectrometry analysis

LC-MS/MS was performed on an Orbitrap Ascend Tribrid mass spectrometer equipped with a FAIMS Pro source (Thermo Fisher Scientific) coupled to a Vanquish Neo UHPLC system. Two microliters of each fraction were separated on an Easy-Spray PepMap Neo column (75 µm × 50 cm; Thermo Fisher Scientific) at a flow rate of 300 nL/min using a binary gradient consisting of 3–19% solvent B over 72 min, 19–29% B over 28 min, and 29–41% B over 20 min, followed by a 10 min wash at 95% B and column re-equilibration. Solvent A consisted of 0.1% formic acid in water and solvent B consisted of 0.1% formic acid in acetonitrile. The FAIMS Pro source was operated in standard-resolution mode with a nitrogen carrier gas flow of 4.2 L/min, inner and outer electrode temperatures of 100°C, and a dispersion voltage of −5000 V.

For SILAC quantification in the TMT–SILAC experiment, data-dependent acquisition (DDA) was performed on an Orbitrap Ascend mass spectrometer using three FAIMS compensation voltages (CVs) of −40, −55, and −70 V, with a 1 s cycle time per CV. Full MS scans were acquired in the Orbitrap over an m/z range of 400–1600 at a resolution of 120,000, with a normalized AGC target of 100% and automatic maximum injection time. Precursors with charge states of 2–6 and a minimum intensity of 25,000 were selected for MS/MS, with dynamic exclusion set to 60 s. Selected precursors were isolated using a 0.7 m/z quadrupole isolation window and fragmented by higher-energy collisional dissociation (HCD) at a normalized collision energy of 38%. MS2 spectra were acquired in the Orbitrap at a resolution of 15,000, with a maximum injection time of 27 ms and a first mass of m/z 120. The normalized MS2 AGC target was 200% for CVs of −40 and −55 V and 50% for the −70 V CV.

For TMT quantification, the multiplexed TMT-labeled samples were analyzed separately using data-dependent synchronous precursor selection (SPS)-MS3 acquisition with two FAIMS compensation voltages (CVs) of −45 and −65 V and a 1.5 s cycle time per CV. Full MS scans were acquired in the Orbitrap over an m/z range of 400–1600 at a resolution of 120,000, with a normalized AGC target of 100% and automatic maximum injection time. Precursors with charge states of 2–6 and a minimum intensity of 5,000 were selected for MS/MS, with dynamic exclusion set to 45 s. Selected precursors were isolated using a 0.7 m/z quadrupole isolation window and fragmented by collision-induced dissociation (CID) at a normalized collision energy of 30%. MS2 spectra were acquired in the ion trap at Turbo scan rate with a normalized AGC target of 100% and a maximum injection time of 35 ms. For TMT reporter-ion quantification, up to 10 fragment ions were selected by synchronous precursor selection (SPS) using a 2 m/z isolation window and subjected to higher-energy collisional dissociation (HCD) at a normalized collision energy of 55%. MS3 spectra were acquired in the Orbitrap at a resolution of 45,000 over an m/z range of 100–500, with a normalized AGC target of 200% and a maximum injection time of 200 ms.

#### Database search

Raw data were processed using Proteome Discoverer 3.0 (Thermo Fisher Scientific) with the Sequest HT search engine against a combined SwissProt human protein database (20,340 entries; downloaded on February 05, 2025) and Toxoplasma gondii ME49 protein database (8,318 entries; downloaded on June 18, 2025). Searches were performed with full trypsin specificity, allowing up to two missed cleavages. The precursor mass tolerance was set to 10 ppm, and fragment mass tolerances were set to 0.2 Da for the SILAC search and 0.6 Da for the TMT search. Peptide lengths were restricted to 6–144 amino acids for the SILAC search and 7–30 amino acids for the TMT search. Peptide-spectrum matches were validated using Percolator with a concatenated target-decoy strategy and filtered at a strict false discovery rate (FDR) of 1%.

For TMT quantification, carbamidomethylation of cysteine (+57.021 Da) and TMT6plex labeling of peptide N-termini (+229.163 Da) were specified as static modifications. Variable modifications included oxidation of methionine (+15.995 Da), heavy arginine (^13^C_6_^15^N_4_; +10.008 Da), and heavy TMT6plex-labeled lysine (+237.177 Da), corresponding to the combined mass shift of SILAC Lys8 and TMT6plex labeling. Protein N-terminal methionine loss (−131.040 Da) was also included as a dynamic modification. Reporter ion intensities were extracted using the Reporter Ions Quantifier node with a 20 ppm integration tolerance and the Most Confident Centroid method. Quantification was restricted to FTMS HCD-MS3 spectra, with an average reporter signal-to-noise threshold of 10, a co-isolation threshold of 50%, and an SPS mass-match threshold of 65%.

For SILAC quantification, a separate Proteome Discoverer workflow was used. Carbamidomethylation of cysteine (+57.021 Da) was specified as a static modification. Variable modifications included oxidation of methionine (+15.995 Da), deamidation of asparagine and glutamine (+0.984 Da), TMT6plex-labeled lysine (+229.163 Da), heavy TMT6plex-labeled lysine (+237.177 Da), heavy arginine (+10.008 Da), and TMT6plex labeling of peptide N-termini (+229.163 Da). Protein N-terminal modifications included acetylation (+42.011 Da), methionine loss (−131.040 Da), and methionine loss with acetylation (−89.030 Da). SILAC precursor quantification was performed using the Precursor Ions Quantifier node.

### 2. TMTpro-18 proteomic analysis

#### Parasite culture and sample collection

The TIR1, mAID-3HA-DDX60, and mAID-3HA-thioredoxin parasite lines were each used to infect confluent HFF monolayers at a density of approximately 3×107 parasites per D150 dish (four dishes per cell line). The following day, two dishes per line were treated with 500 µM IAA, while the remaining two dishes received an equivalent volume of ethanol as a vehicle control. After approximately 14.5 h of treatment, parasites were harvested by scraping infected monolayers into ice-cold intracellular buffer (25 mM HEPES-KOH pH 7.5, 142 mM KCl, 5 mM MgCl2, 5 mM NaCl), followed by mechanical disruption by passage through a 25-gauge needle (three passes). The parasite suspension was filtered through a 3 µm Isopore™ membrane filter (Millipore; # TSTP04700) to remove host cell debris and centrifuged at 1,200 × g for 10 minutes at 4°C. Parasite pellets were washed three times with intracellular buffer, flash-frozen in liquid nitrogen, and stored at –80°C.

#### Protein extraction, TMTpro-18 labeling, and peptide fractionation

Following the collection of three independent biological replicates, parasite pellets were lysed in RIPA buffer (Thermo Fisher Scientific; #89900) supplemented with protease and phosphatase inhibitors (Thermo Fisher Scientific; #A32961) for 10 min on ice with gentle agitation. Lysates were clarified by centrifugation at 21,130 × g for 10 min at 4°C. Protein concentrations were determined using the Pierce™ BCA Protein Assay Kit (Thermo Fisher Scientific; #A65453), and sample inputs were normalized across all conditions to approximately 71.3 µg of protein per sample in equal volumes.

Normalized protein samples were submitted to the University of Michigan Proteomics Resource Facility for quantitative mass spectrometry analysis. Samples were proteolyzed and isotopically labeled using the TMTpro™ 16plex Label Reagent Set (Thermo Fisher Scientific; #AA401310) supplemented with TMTpro-134C and TMTpro-135N Label Reagents (Thermo Fisher Scientific; #ZI372608) to generate an 18-plex labeling scheme. Briefly, cysteine residues were reduced and alkylated prior to protein precipitation of six volumes of ice-cold acetone and overnight incubation at −20°C. Labeled protein was collected by centrifugation, air-dried, and resuspended in 100 µl of 0.1 M triethylammonium bicarbonate (TEAB). Samples were digested overnight at 37°C with trypsin at an enzyme-to-protein ratio of 1:40 with continuous agitation on a thermomixer.

TMTpro reagents were reconstituted in 20 µl of anhydrous acetonitrile and incubated with the peptide samples for 1 h at room temperature. Labeling reactions were quenched with 8 µl of 5% hydroxylamine for 15 min, and all labeled samples were subsequently pooled and dried by vacuum centrifugation. The combined peptide sample (∼200 µg) was fractionated into eight fractions using a Pierce High-pH Reversed-Phase Peptide Fractionation Kit (Thermo Scientific, Cat# 84868). according to the manufacturer’s instructions. Fractions were dried and reconstituted in 9 µL of 0.1% formic acid in 2% acetonitrile prior to LC-MS/MS analysis.

#### LC-MS/MS analysis

Peptide fractions were analyzed using an Orbitrap Ascend Tribrid mass spectrometer equipped with a FAIMS Pro interface (Thermo Fisher Scientific) coupled to a Vanquish Neo UHPLC system. For each injection, 2 µL of sample was loaded onto an EASY-Spray PepMap Neo column (75 µm i.d. × 50 cm; Thermo Fisher Scientific). Peptides were separated at a flow rate of 300 nL/min using 0.1% formic acid in water (solvent A) and 0.1% formic acid in acetonitrile (solvent B). The 136-min LC method comprised an initial hold at 3% B for 3 min, followed by gradients of 3–19% B over 72 min, 19–29% B over 28 min, and 29–41% B over 20 min. Solvent B was then increased to 95% over 3 min and maintained at 95% for 10 min, followed by post-run column re-equilibration. Electrospray ionization was performed in positive-ion mode at a spray voltage of 1.9 kV, with an ion transfer tube temperature of 305°C.

#### FAIMS and real-time search multinotch-MS3 data acquisition

The FAIMS Pro interface was operated in standard-resolution mode with a total carrier gas flow of 4.2 L/min. Data were acquired using two alternating compensation voltages (CVs) of −45 and −65 V, with a cycle time of 1.5 s per CV.

Data-dependent acquisition was performed using a synchronous precursor selection (SPS)-MS3 workflow. Full MS scans were acquired in the Orbitrap over an m/z range of 400–1600 at a resolution of 120,000, with a normalized AGC target of 100% and an automatic maximum injection time. Precursors with charge states of 2–6 and a minimum intensity of 5,000 were selected for MS/MS, with dynamic exclusion set to 45 s. Selected precursors were isolated using a 0.7 m/z quadrupole isolation window and fragmented by collision-induced dissociation (CID) at a collision energy of 30%. MS2 spectra were acquired in the ion trap at the Turbo scan rate, with a normalized AGC target of 100% and a maximum injection time of 35 ms.

For TMTpro reporter ion quantification, up to 10 MS2 fragment ions were selected by SPS using a 2 m/z isolation window and fragmented by higher-energy collisional dissociation (HCD) at a normalized collision energy of 55%. MS3 spectra were acquired in the Orbitrap over an m/z range of 100–500 at a resolution of 45,000, with a normalized AGC target of 200% and a maximum injection time of 200 ms.

#### Database search

Raw data were processed using Proteome Discoverer 3.0 (Thermo Fisher Scientific) with the Sequest HT search engine against a combined SwissProt human protein database (20,340 entries; version 2025-02-05) and Toxoplasma gondii ME49 protein database (8,318 entries; version 2025-06-18). Searches were performed with full trypsin specificity, allowing up to two missed cleavages and peptide lengths of 7–30 amino acids. Precursor and fragment mass tolerances were set to 10 ppm and 0.6 Da, respectively. Carbamidomethylation of cysteine (+57.021 Da) and TMTpro labeling of lysine residues and peptide N-termini (+304.207 Da) were specified as static modifications. Methionine oxidation (+15.995 Da) and protein N-terminal methionine loss (−131.040 Da) were included as dynamic modifications. Peptide-spectrum matches were rescored using INFERYS and validated using Percolator with a concatenated target–decoy strategy and a strict FDR target of 1%. Peptide and protein validation used strict FDR targets of 1%. Reporter ion intensities were extracted from FTMS HCD-MS3 spectra using the Reporter Ions Quantifier node with a 20 ppm integration tolerance and the Most Confident Centroid method. Quantification used an average reporter signal-to-noise threshold of 10, a co-isolation threshold of 60%, and an SPS mass-match threshold of 40%.

#### MS data analysis

Because the T. gondii-infected samples contained host-derived human proteins, all database searches were performed against a combined human and T. gondii ME49 protein database. For TMT quantification, reporter ion intensities were normalized using the Total Peptide Amount setting in Proteome Discoverer, with peptides from both the human and T. gondii datasets included, and summarized at the protein level. The resulting normalized protein abundances were filtered to retain only T. gondii ME49 proteins, followed by median normalization across samples before statistical analysis.

For SILAC quantification, light and heavy precursor intensities were summed for each protein to generate total protein abundance values, which were subsequently normalized using the total summed protein abundance across both species in each sample. Following normalization, human proteins were removed, and only T. gondii ME49 proteins were retained for biological interpretation.

Proteins quantified in at least two of three biological replicates in either group of each comparison were retained for statistical analysis. Protein abundances were log₂-transformed before statistical testing, and no missing-value imputation was performed. Statistical analysis was carried out using Perseus^76^ (v1.6.15.0). Differential protein abundance was assessed using two-sided Student’s t-tests with permutation-based false discovery rate control (FDR = 0.05; S₀ = 0.1). Results were visualized using volcano plots.

### Statistical analysis

Statistical analysis of the proteomics data in Figs. 4i and 5k is described in “MS data analysis”. All other statistical analyses were performed in R. For all mixed models (lme4), biological replicate (trial) was included as a random intercept, and pairwise comparisons used estimated marginal means (emmeans) with Tukey adjustment; P < 0.05 was considered significant. For Fig. 5c, HA/actin ratios were modeled with treatment time (control, 10, 30, 60 and 120 min) as a fixed effect, with the control as the reference level (lmerTest). For Figs. 5e and 5f, plaque size and plaque number were modeled with genotype, treatment (vehicle or IAA) and their interaction as fixed effects. For Fig. 5h, replication (number of vacuoles with 1, 2, 4, 8 or 16 parasites) was analyzed with a negative binomial generalized linear mixed model (glmer.nb) with genotype, treatment and their interaction as fixed effects and the log of the total vacuole count as an offset. For Fig. 5j, BAG1/actin ratios from the differentiation assay were modeled with genotype, treatment and their interaction as fixed effects, with treatment effects compared within each genotype and genotype effects within each treatment.

### Figures and text

All structural figures were generated using UCSF ChimeraX^77^. AI-assisted language tools, including Grammarly and ChatGPT, were used to correct typographical errors, improve clarity, and reduce word count.

## Acknowledgements

Proteomic analyses were conducted with technical support from the Proteomics Resource Facility (RRID: SCR_026723) at the University of Michigan. Cryo-EM data were collected with technical support from the Cryo-Electron Microscopy Lab (RRID: SCR_021343) at the University of Michigan. We thank Tracey Schultz for technical assistance, Drs. Dominique Soldati-Favre and L. David Sibley for antibodies, Sebastian Lourido for helpful discussions, and the contributors to ToxoDB for invaluable resources to our work. This work was supported by grants from the US National Institute of Health, including R01NS140149 (J.B.Q.), R01AI120607 (V.B.C.), American Heart Association (25CDA1450206 to F.W.) and the Knights Templar Eye Foundation (F.W.). Rogel Cancer Center – (NIH Award Number P30 CA046592) (J.B.Q.), LSI computer cluster (S10OD030275) (J.B.Q.),

## Data and code availability

Atomic coordinates have been deposited in the Protein Data Bank (PDB) under accession codes 40QT (43S-DDX60 complex), 40QU (eIF3-deficient 43S–DDX60 complex) and 40QV (DDX60–Trx1 complex). The corresponding cryo-EM density maps have been deposited in the Electron Microscopy Data Bank (EMDB) under accession codes EMD-90380, EMD-90381 and EMD-90382, respectively. All relevant source data are provided with this paper. Raw sequencing data (ribosome profiling and RNA-seq) and processed count matrices will be deposited in the NCBI Gene Expression Omnibus (GEO) under accession number XXXX.

All data processing and analysis code is available at https://github.com/Bohlenlab/Tgondii-DDX60-Riboseq, including the computational pipelines for both ribosome profiling experiments, RNA-seq processing scripts and analysis scripts used to generate all panels in Figs. 6 and 7 and the corresponding Extended Data figures.

## Author contributions

F.W. and W.D. performed the experiments in *T. gondii*, including cryoEM sample preparation, data acquisition and processing, atomic model building and refinement, functional studies, and sample preparation for ribosome profiling. M.L.D.C. and Y.H. determined the structure of *L. tarentolae* DDX60. R.M. contributed to atomic model building of the *T. gondii* eIF3 complex. A.F., J.C. and J.R.P. contributed to the ribosome profiling experiments following 1 h of DDX60 depletion. E.M. and S.P.-D. performed the mass spectrometry studies in *P. falciparum*. I.B. and J.B. prepared the ribosome profiling libraries for the 2 h DDX60 depletion experiments and analyzed the ribosome profiling data. V.B.C. and J.B.Q. secured funding, designed the experiments and supervised the experimental work. J.B.Q. coordinated the research. F.W., W.D., J.B., V.B.C. and J.B.Q. wrote the manuscript with input from all authors.

