## Supplemental figures for "DDX60 and thioredoxin define a distinct translation initiation machinery in apicomplexan parasites"

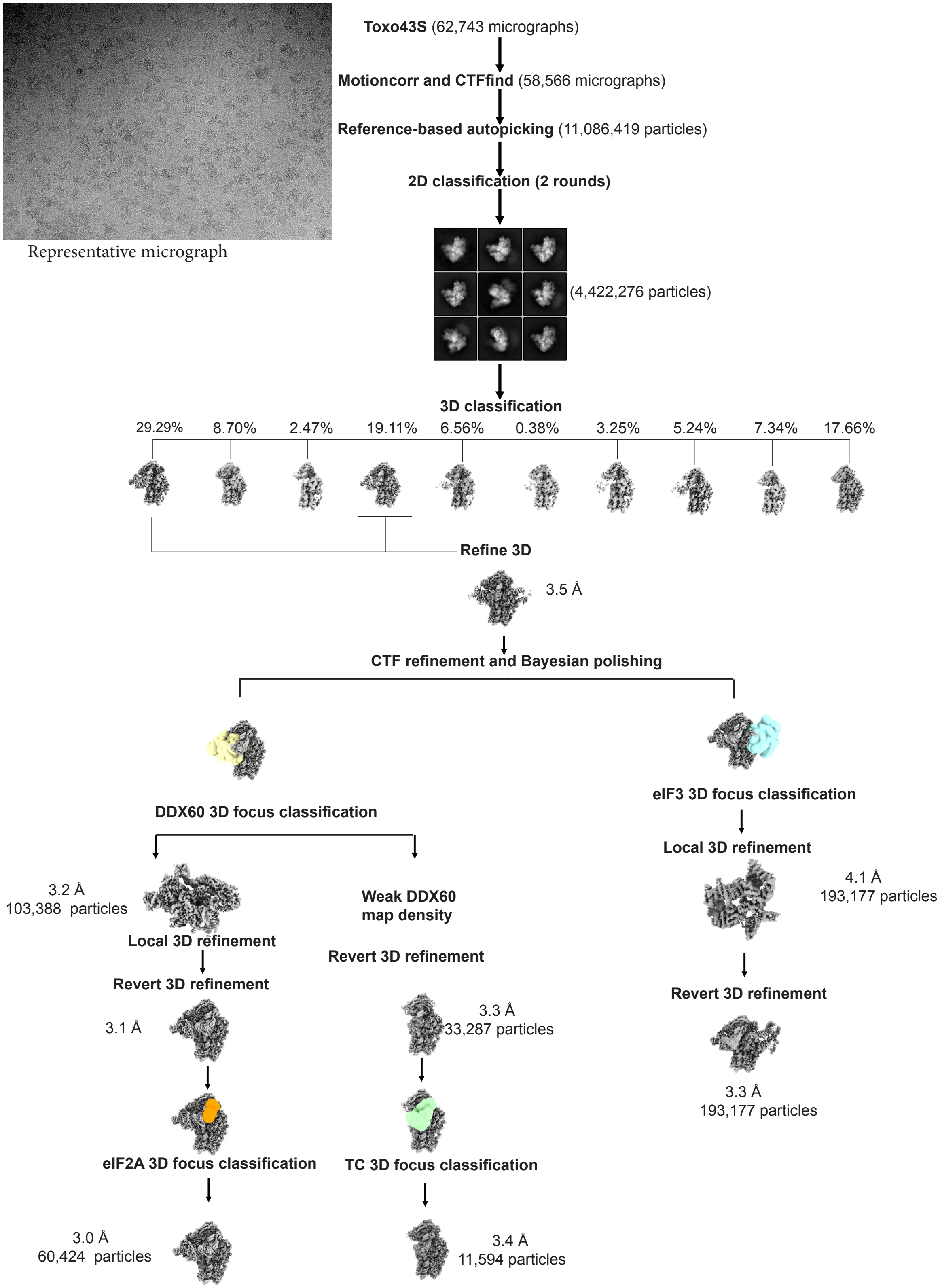



**Extended Data Fig. 1: CryoEM data processing of native *T. gondii* 43S pre-initiation complexes.** Flowchart illustrating particle selection, two-dimensional (2D) and three-dimensional (3D) classification, contrast transfer function (CTF) refinement, Bayesian polishing, focused classification and refinement. A representative cryoEM micrograph and selected 2D class averages are shown. Particle numbers and map resolutions are indicated at the corresponding processing steps. Coloured regions indicate masks used for focused classification.

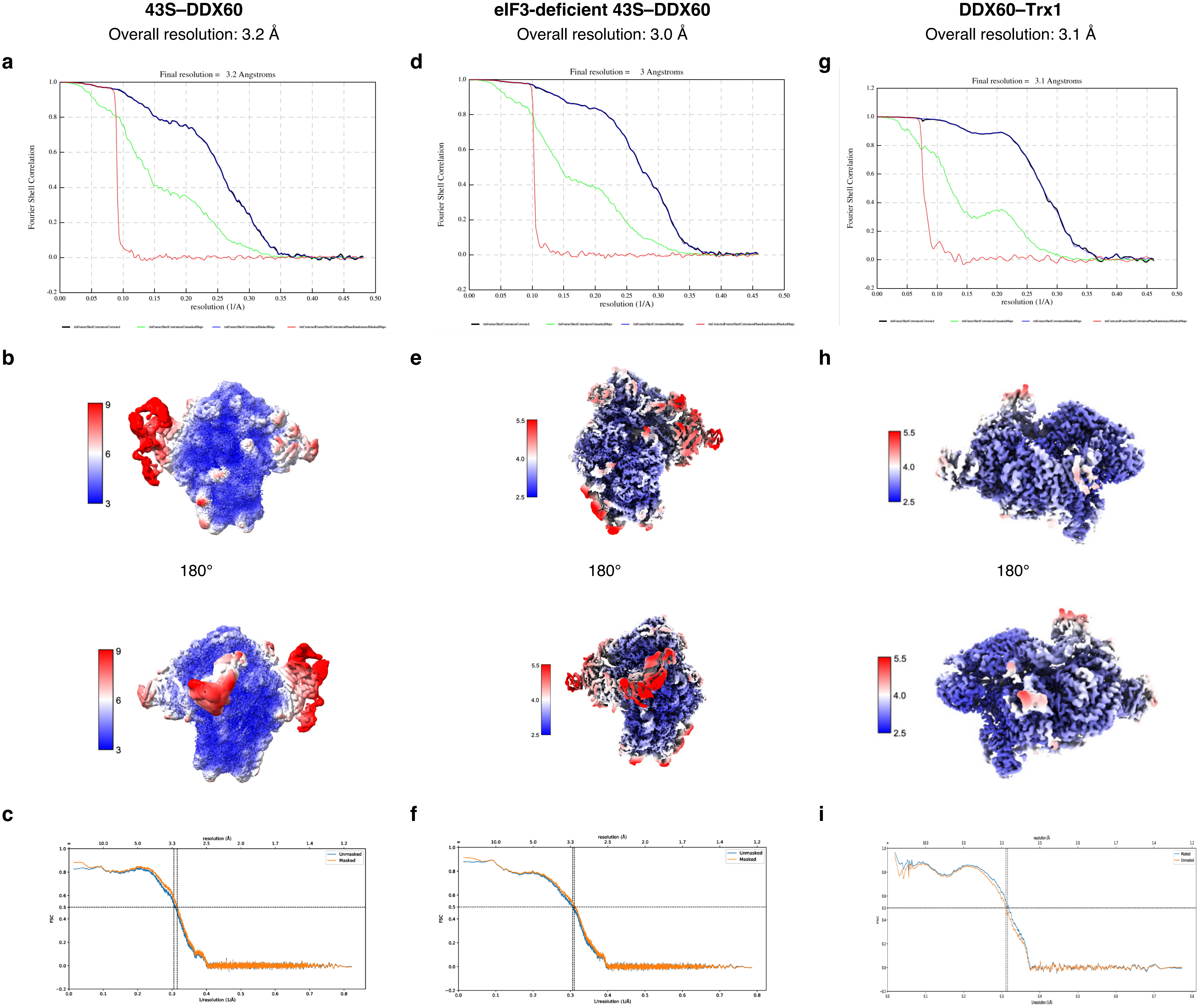



**Extended Data Fig. 2: Cryo-EM map resolution and atomic model validation.** **a–c,** *T. gondii* 43S–DDX60 complex (3.2 Å). **d–f,** eIF3-deficient 43S–DDX60 complex (3.0 Å). **g–i,** DDX60–Trx1 complex (3.1 Å). **a, d, g,** Fourier shell correlation (FSC) curves for the cryo-EM reconstructions. **b, e, h,** Cryo-EM density maps coloured by local resolution (Å), shown in two views rotated by 180°. **c, f, i,** FSC curves for atomic model-to-map agreement.

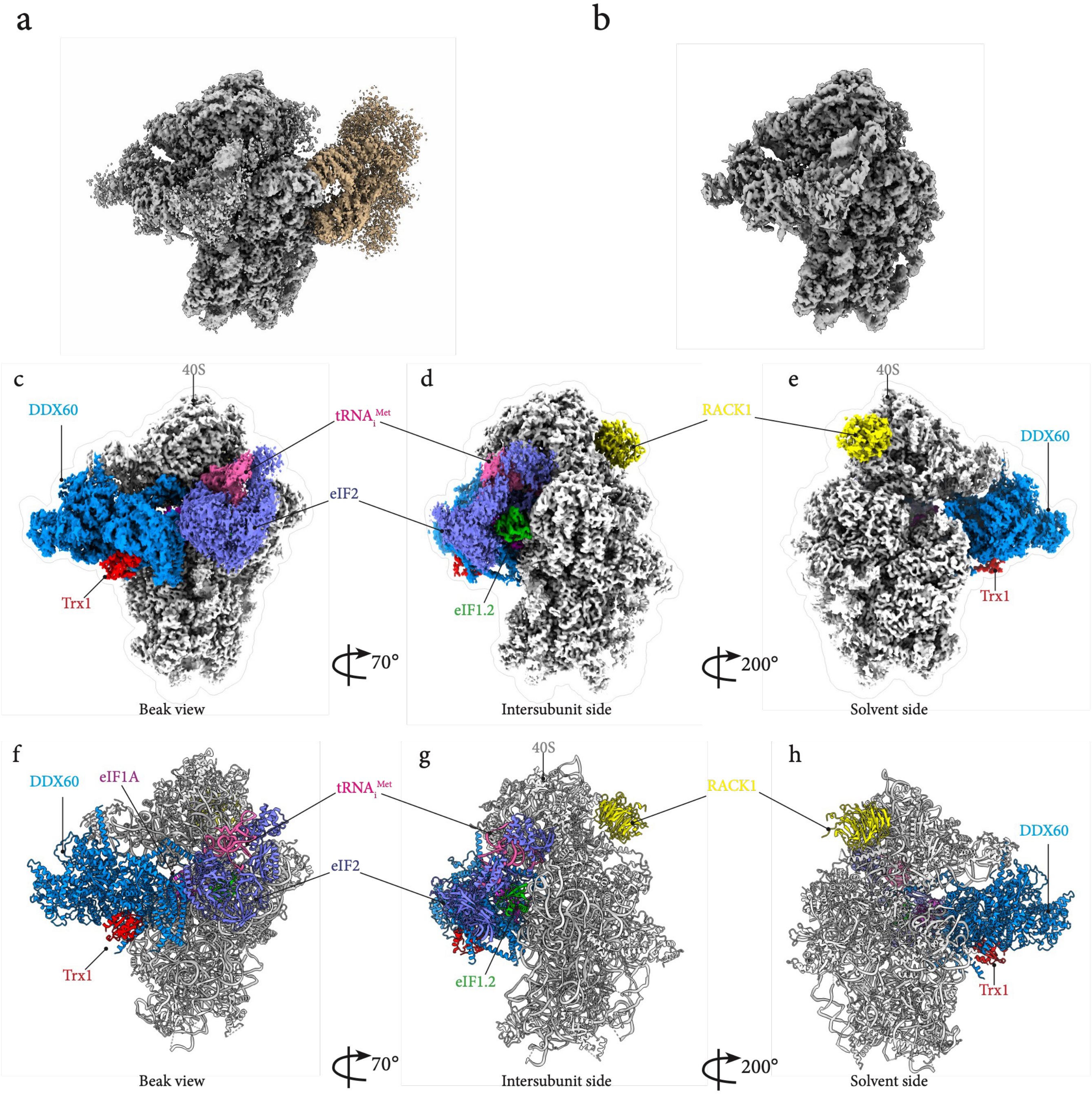


**Extended Data Fig. 3: CryoEM reconstructions and atomic model of the native *T. gondii* 43S pre-initiation complex**. a,b, CryoEM maps of the 43S complex containing DDX60 and Trx1 in the presence (a) or absence (b) of eIF3. The eIF3 complex is shown in brown. c–e, Three views of the segmented cryoEM map of the 43S complex lacking eIF3. f–h, Corresponding views of the atomic model. Individual components of the complex are coloured and labelled as indicated.

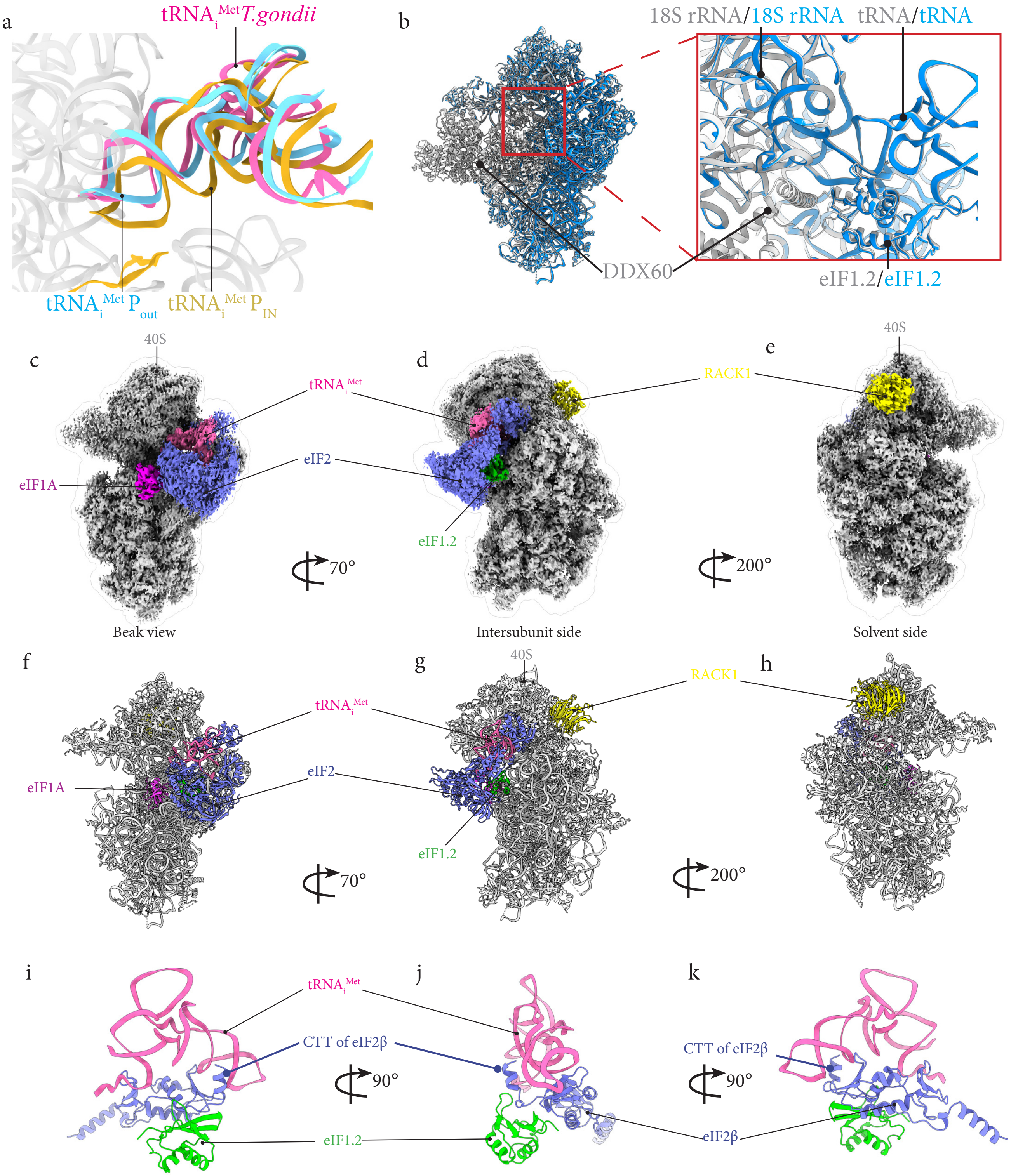


**Extended Data Fig. 4: Structural organization of the *T. gondii* 43S complex and positioning of the initiator tRNA.** **a,** Structural comparison of $tRNA_i^{Met}$ in the *T. gondii* 43S complex with previously reported $P_{out}$ (PDB: 3ZKM) and $P_{in}$ (PDB: 6MZW) conformations. **b,** Superposition of 43S complexes containing (grey) or lacking (blue) DDX60 and Trx1. The inset shows a close-up view of the ribosomal P site. **c–e,** Three views of the segmented cryoEM map of the 43S complex lacking eIF3, DDX60 and Trx1. **f–h,** Corresponding views of the atomic model. **i–k,** Three views of the C-terminal tail (CTT) of eIF2β extending into the ribosomal P site and interacting with eIF1.2 and $tRNA_i^{Met}$.

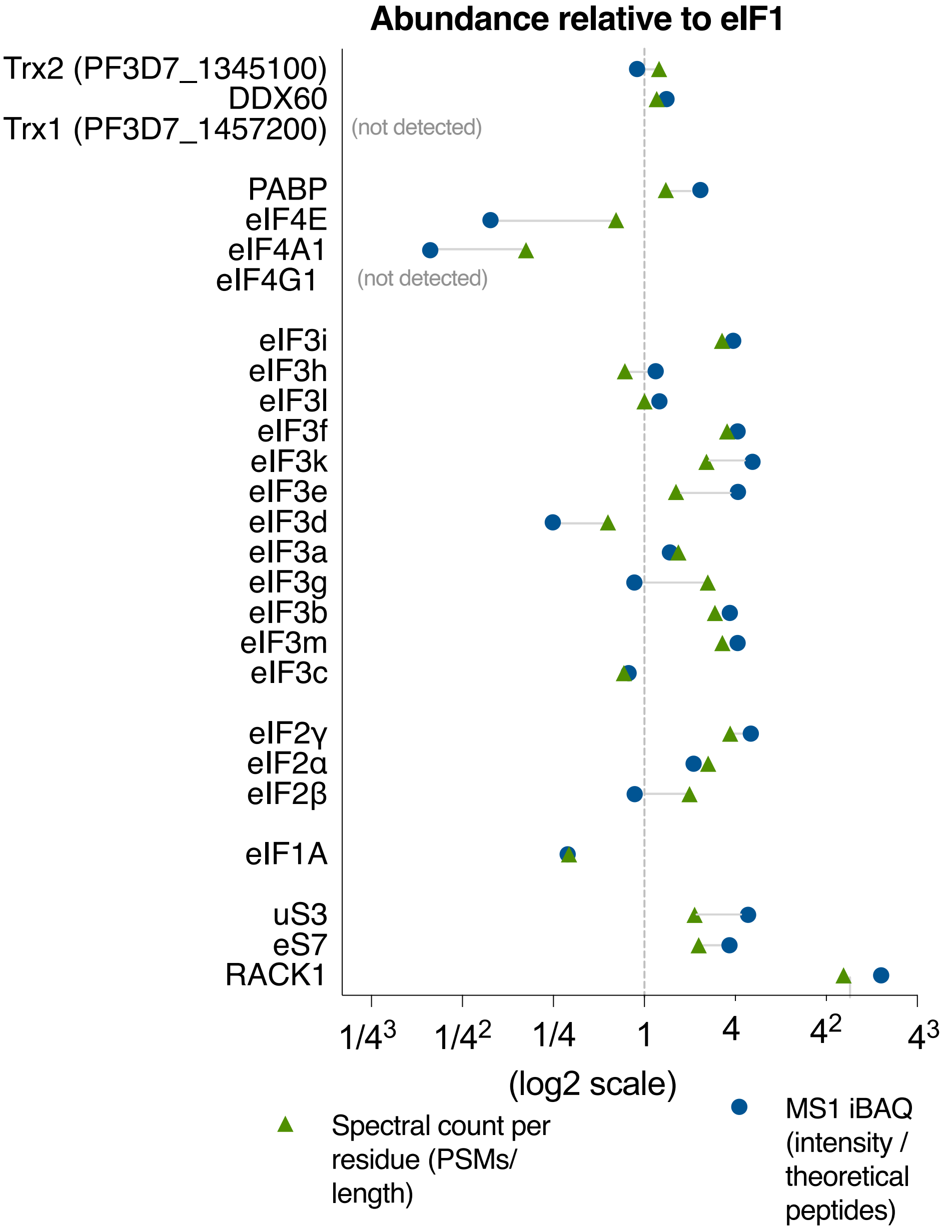


**Extended Data Fig. 5: Mass spectrometry analysis of RAPPL-purified ribosomal complexes from *P. falciparum*.** Relative abundance of selected translation initiation factors, ribosomal proteins, DDX60 and thioredoxins recovered by RNA affinity purification using poly-lysine (RAPPL). Protein abundance was estimated using spectral counts normalized to protein length (green triangles) and intensity-based absolute quantification (iBAQ; blue circles). Values are normalized to the corresponding abundance of eIF1 and displayed on a $log_2$ scale. Proteins not detected by mass spectrometry are indicated.

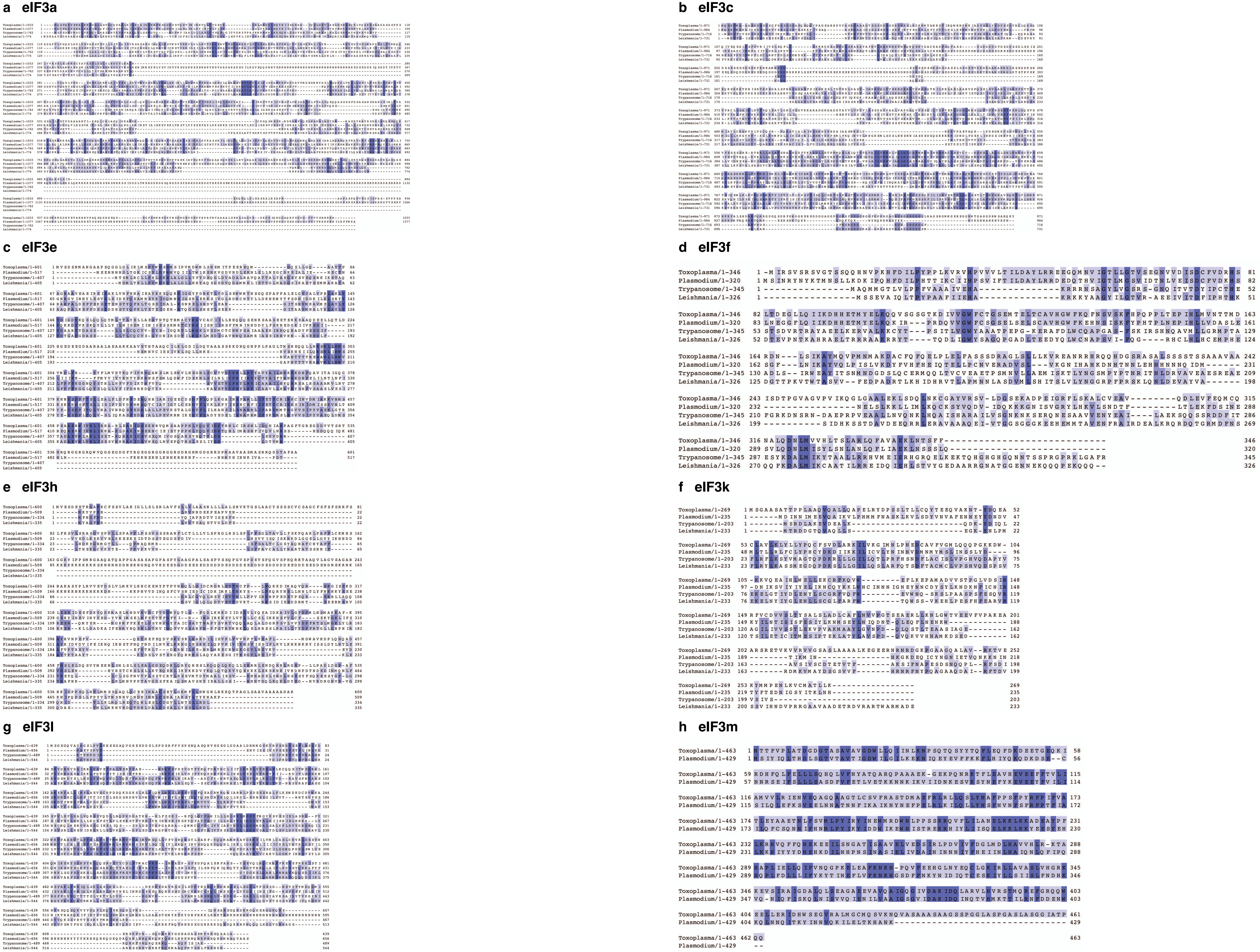



**Extended Data Fig. 6: Sequence conservation of eIF3 core subunits across apicomplexan and kinetoplastid parasites. A-g,** Multiple sequence alignments of eIF3a (**a**), eIF3c (**b**), eIF3e (**c**), eIF3f (**d**), eIF3h (**e**), eIF3k (**f**) and eIF3l (**g**) from *T. gondii*, *P. falciparum*, *T. cruzi* and *L. major*. **h,** Sequence alignment of eIF3m from *T. gondii* and *P. falciparum*. Blue shading indicates the degree of sequence conservation, and dashes indicate alignment gaps.

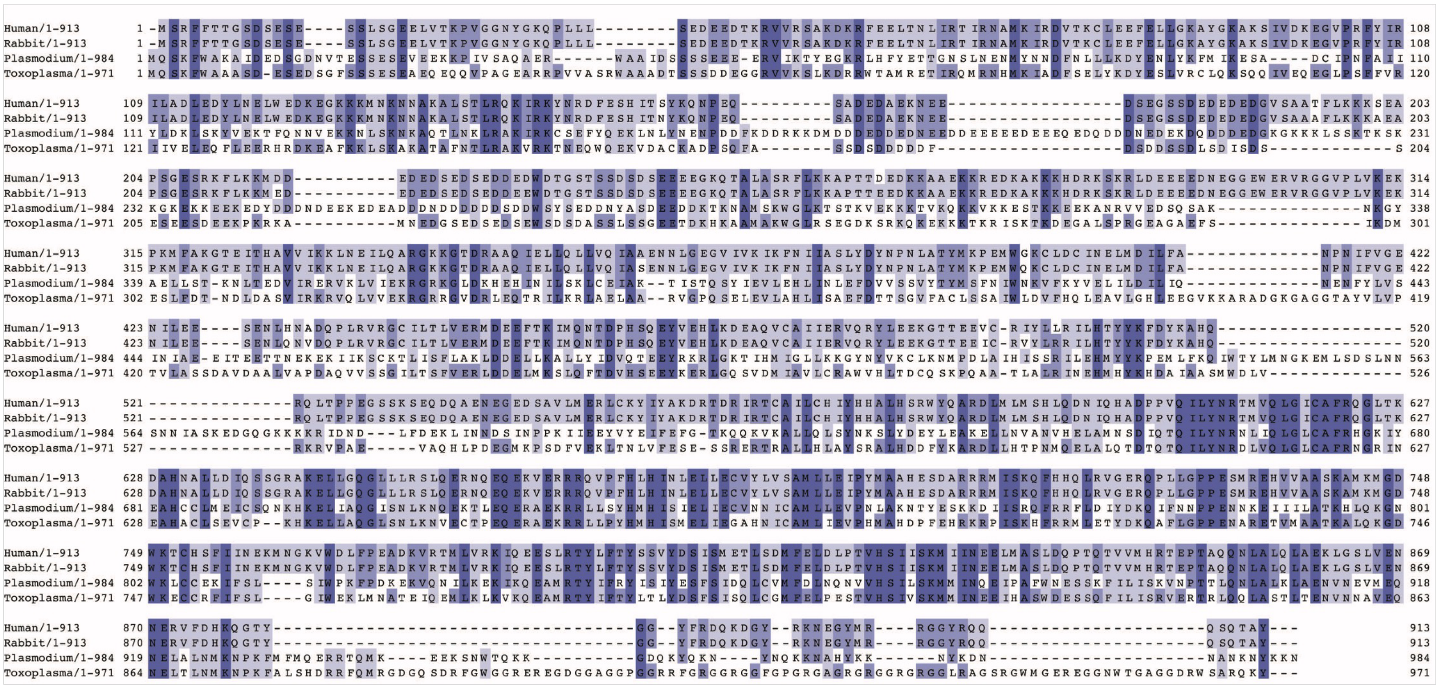


**Extended Data Fig. 7: Sequence conservation of eIF3c between mammals and apicomplexan parasites.** Multiple sequence alignment of eIF3c from human, rabbit, *P. falciparum* and *T. gondii*. Blue shading indicates the degree of sequence conservation, and dashes indicate alignment gaps.

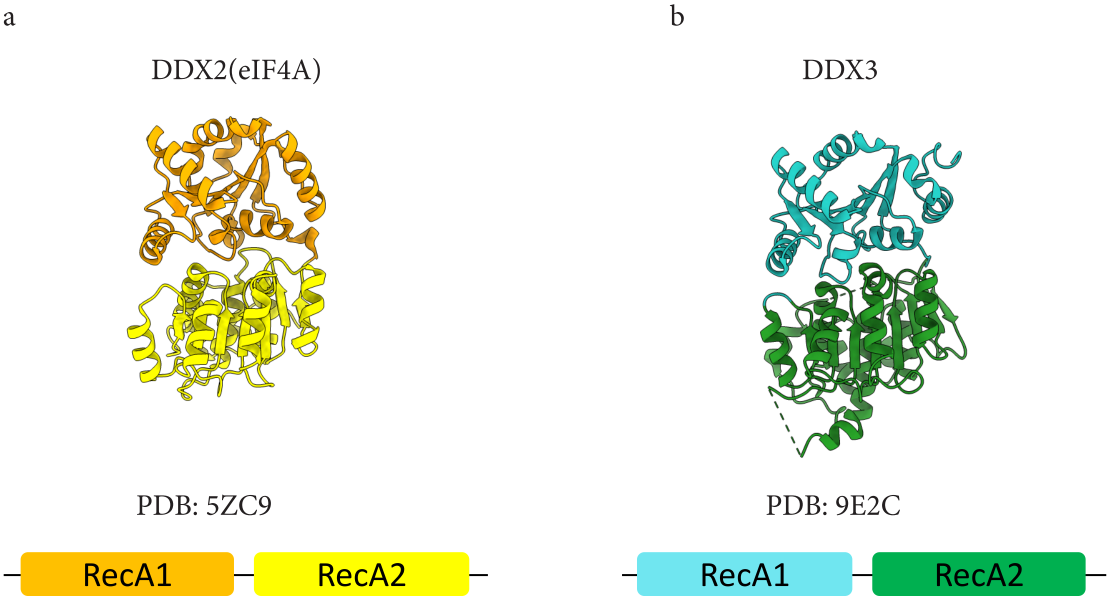


**Extended Data Fig. 8: Structural organization of canonical DEAD-box RNA helicases involved in translation initiation.** **a,b,** Atomic models of eIF4A (DDX2; PDB: 5ZC9) (**a**) and DDX3 (PDB: 9E2C) (**b**), showing the conserved architecture of the two RecA-like domains. Both helicases lack the extensive domain insertions observed within the RecA2 domain of *T. gondii* DDX60.

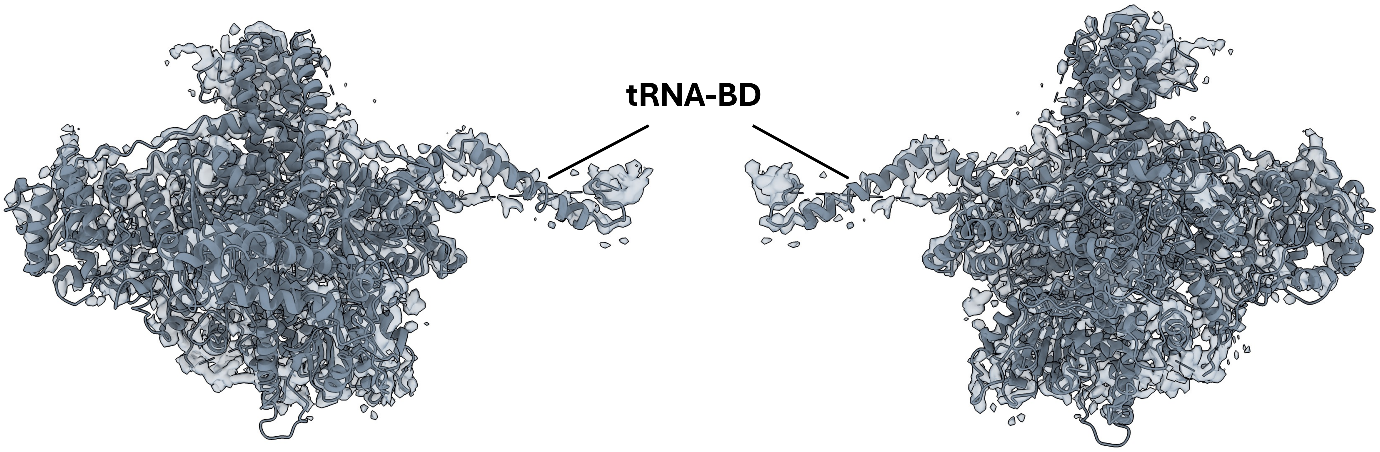


**Extended Data Fig. 9: Structure of *Leishmania tarentolae* DDX60.** Two views of the atomic model of *L. tarentolae* DDX60 fitted into the corresponding cryoEM density map. The tRNA-binding domain (tRNA-BD), which protrudes from the RecA2 domain, is indicated in both views.

**a**

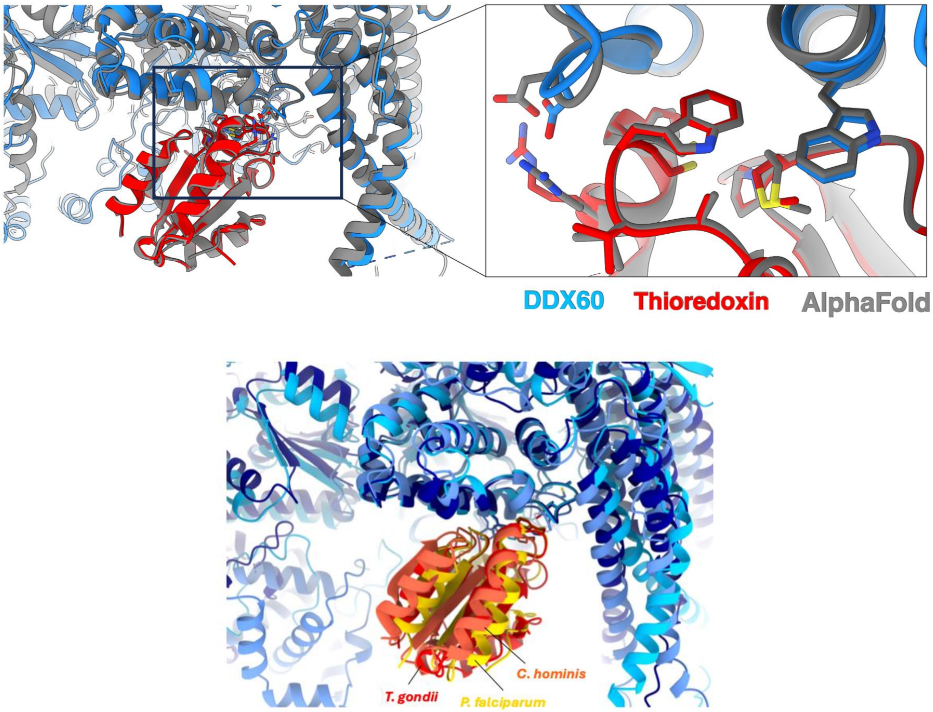


**Extended Data Fig. 10: AlphaFold prediction of the DDX60-Trx1 interaction in apicomplexan parasites.** Top, superposition of the cryoEM structure of the *T. gondii* DDX60-Trx1 complex with the AlphaFold-predicted model (grey). DDX60 and Trx1 are shown in blue and red, respectively. The inset shows a close-up view of the interaction between DDX60 and the Trx1 active-site loop. Bottom, structural comparison of AlphaFold-predicted DDX60-thioredoxin complexes from *T. gondii*, *P. falciparum* and *C. hominis*.

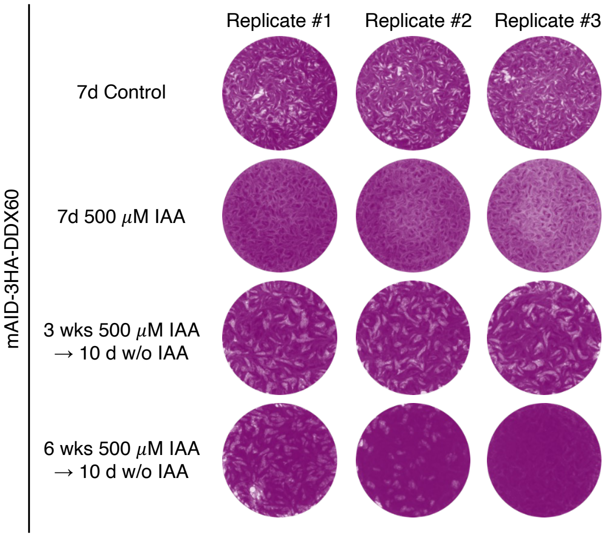


**Extended Data Fig. 11: Recovery of parasite replication following prolonged DDX60 depletion.** Representative plaque assays of mAID–3×HA–DDX60 parasites cultured for 7 days in the presence of vehicle or 500 μM IAA, or for 3 or 6 weeks in the presence of 500 μM IAA followed by 10 days of culture in IAA-free medium. Plaque formation following IAA withdrawal demonstrates that the growth defect induced by prolonged DDX60 depletion is reversible. Three biologically independent replicates are shown.

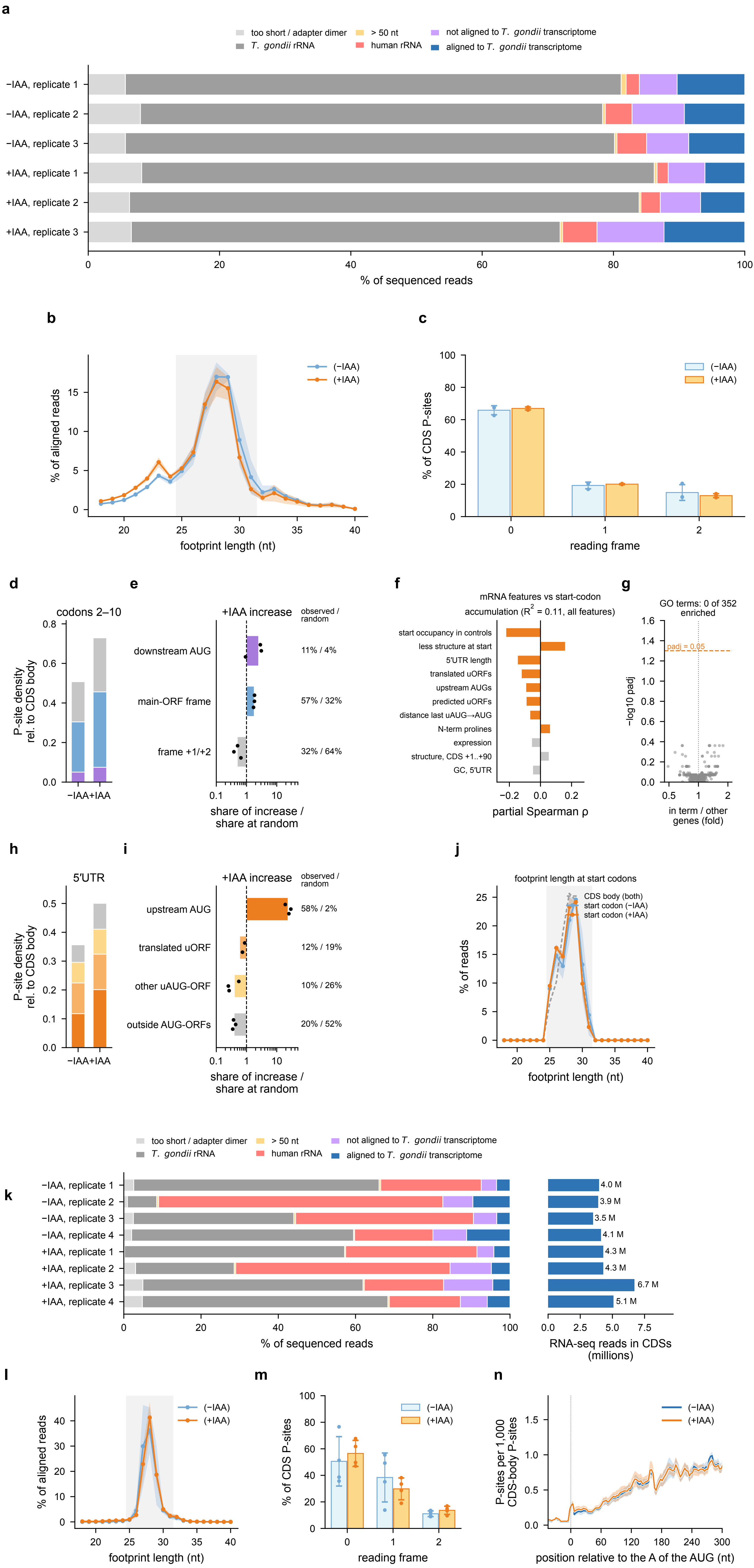


**Extended Data Fig. 12: Quality control of both ribosome-profiling experiments and origin of the ribosomes at initiation sites.**

**a,** Fate of the sequenced reads per library, in the processing order of the key. **b,** Footprint length distribution; shaded band, the 25–31 nt window used throughout. **c,** Reading frame of the CDS-body P-sites; points, individual libraries. **d,** P-site density in codons 2–10 relative to the CDS body, by position class; shading as in e. **e,** Share of the +IAA increase in codons 2–10 carried by each class, divided by the share expected at random (log scale; dashed line, random expectation). Points, batch-matched pairs; right, observed share/share expected at random. **f,** Partial Spearman correlation of mRNA features with the per-transcript increase in start-codon occupancy, all features fitted jointly (n = 1,552 transcripts). Orange, padj < 0.05; grey, not significant; title, $R^2$ of the full model. **g,** GO rank test on the same values; each point is a GO term. Dashed line, padj = 0.05. **h,i,** As in d and e for the 5′UTR, with positions classified by upstream AUG content. **j,** Footprint length at main-ORF start codons, with the CDS body of the same libraries as reference (grey dashed). **k,** Read fate of the 1 h libraries as in a; right, depth of the matched RNA-seq as reads assigned to coding sequences. **l,m,** Footprint lengths and reading frame of the 1 h libraries, as in b and c. **n,** Metagene of the 1 h libraries from the start codon into the CDS (n = 3,852 transcripts); dashed line, the A of the AUG. Note the smaller y range than in Fig. 6a. a–j, 2 h depletion (n = 3 batch-matched pairs); k–n, 1 h depletion (n = 4 pairs) of biologically independent samples. Data are the mean ± s.d. over pairs. All tests are two-sided and Benjamini–Hochberg adjusted where stated; see Methods.

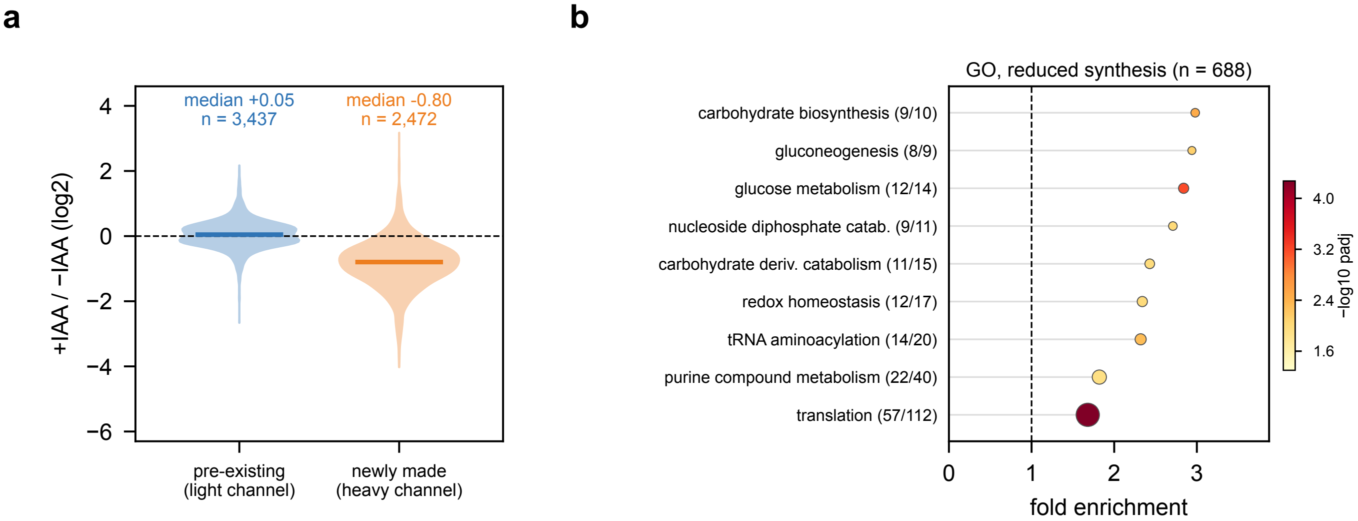


**Extended Data Fig. 13: Pre-existing versus newly made protein, and the processes with reduced synthesis. a,** Change upon depletion for the pre-existing (light) and the newly made (heavy) protein fraction. Violins, distribution over proteins; bar, median; above each violin, median and n proteins; dashed line, no change. **b,** GO biological processes enriched among the proteins with reduced synthesis (two-sided hypergeometric test, Benjamini–Hochberg adjusted; the nine most significant terms). Parentheses, hit genes/annotated genes; dot size, hit genes; colour, −log10 padj; dashed line, no enrichment. n = 3 biologically independent samples per condition. See Methods for the definition of the protein sets and the enrichment test.
