## Supplemental Table 2 for "DDX60 and thioredoxin define a distinct translation initiation machinery in apicomplexan parasites"

### Extended Data Table 2: Cryo-EM data collection, refinement and validation statistics

| **Data collection and processing** | 43S_DDX60<br>PDB-40QT<br>EMD-90380 | Toxo_43S_DDX60_eIF3-deficient<br>PDB-40QU<br>EMD-90381 | DDX60 and TRX1<br>PDB-40QV<br>EMD-90382 |
| --- | --- | --- | --- |
| Magnification | 105,000 | 105,000 | 105,000 |
| Voltage (kV) | 300 | 300 | 300 |
| Electron exposure (e–/$Å^2$) | 1.0461 | 1.0461 | 1.0461 |
| Defocus range (μm) | -1.2 to -3.0 | -1.2 to -3.0 | -1.2 to -3.0 |
| Pixel size (Å) | 0.832 | 0.832 | 0.832 |
| Symmetry imposed | C1 | C1 | C1 |
| Initial particle images (no.) | 4,422,276 | 4,422,276 | 4,422,276 |
| Final particle images (no.) | 193,177 | 60,424 | 103,388 |
| Map resolution (Å)<br>FSC threshold | 3.15<br>0.143 | 3.03<br>0.143 | 3.09<br>0.143 |
| Map resolution range (Å) | 3.0 to 9.0 | 2.5 to 5.5 | 2.5 to 5.5 |
| **Refinement** | | | |
| Initial model used (PDB code) | 5XXU and Alpha-fold predicated model of DDX60 and Alpha-fold predicated model of eIF3 | 5XXU and Alpha-fold predicated model of DDX60 | Alpha-fold predicated model of DDX60 |
| Model resolution (Å)<br>FSC threshold | 3.2<br>0.5 | 3.2<br>0.5 | 3.2<br>0.5 |
| Model resolution range (Å) | 2.5 to 3.2 | 2.5 to 3.2 | 2.7 to 3.2 |
| Map sharpening *B* factor ($Å^2$) | -10 | -10 | -10 |
| Model composition | | | |
| Non-hydrogen atoms | 115,395 | 98,548 | 24,271 |
| Protein residues | 11,002 | 7,905 | 2,483 |
| Nucleotide | 1,695 | 1,695 | 207 |
| Chains | 54 | 45 | 14 |
| Ligands | ADP: 1<br>MG: 1 | ADP: 1<br>MG: 1 | ADP: 1<br>MG:1 |
| *B* factors ($Å^2$) | | | |
| Protein | 130.38 | 91.90 | 85.48 |
| Nucleotide | 71.77 | 79.88 | 74.61 |
| Ligand | 68.86 | 68.86 | 68.86 |
| R.m.s. deviations | | | |
| Bond lengths (Å) | 0.006 | 0.006 | 0.005 |
| Bond angles (°) | 0.699 | 1.095 | 0.942 |
| Validation | | | |
| MolProbity score | 1.90 | 1.95 | 1.75 |
| Clashscore | 10.23 | 10.84 | 5.47 |
| Rotamer outliers (%) | 0.38 | 0.70 | 1.33 |
| Ramachandran plot | | | |
| Favored (%) | 94.70 | 94.08 | 94.81 |
| Allowed (%) | 5.17 | 5.77 | 5.02 |
| Outliers (%) | 0.14 | 0.15 | 0.16 |
| Model vs Data | | | |
| CC (mask) | 0.80 | 0.77 | 0.85 |
